# Exploring the Hidden Viral Dark Matter of Indian Mid-Ocean Ridge Sediments: Diversity, Environmental Drivers, and Metabolic Potential of Deep-Sea Viral Communities

**DOI:** 10.64898/2026.12.15.774173

**Authors:** Vasanthi Kannayiram, Harini D, Sushmitha TJ, Raman Arunachalam, Vijaya Raghavan Rangamaran, Dharani Gopal, Balaji Ramakrishnan

## Abstract

Deep-sea hydrothermal environments harbour diverse microbial and viral communities that may influence ecosystem functioning and biogeochemical processes. However, viruses associated with Indian Ocean ridge sediments remain poorly characterized. This study investigated viral diversity, taxonomic composition, functional potential and environmental associations in six sediment metaviromes from hydrothermal-influenced regions of the Indian Mid-Ocean Ridge. Metagenomic sequencing and bioinformatic analyses recovered 1,319 candidate viral sequences, which were assessed for quality and completeness using CheckV. Taxonomic analyses showed that bacteriophage-related sequences predominated among classified viral groups, including representatives of Uroviricota and Caudoviricetes. Comparative abundance and diversity analyses revealed shared and sample-specific viral features, together with differences in richness, evenness and community composition among samples. Functional annotation identified 4,164 proteins and 2,268 unique KEGG orthologs. Among 87 unique viral hallmark functions, integration- and lysogeny-associated functions formed the largest category. Predicted metabolic annotations included pathways related to carbohydrate metabolism, nucleotide metabolism and other cellular processes, indicating diverse metabolism-associated gene functions. Environmental analyses identified significant correlations among selected trace metals and between mercury and total organic carbon. However, no associations between viral families and environmental parameters, or between predicted metabolic pathways and environmental parameters, remained significant after false discovery rate correction. These findings expand genomic knowledge of viruses associated with Indian Mid-Ocean Ridge sediments and provide an initial overview of their diversity, taxonomic composition and predicted functional potential. Further investigations involving replicated sampling, broader spatial coverage and direct virus–host interaction analyses are required to clarify the ecological roles of these viral communities in these deep-sea hydrothermal ecosystems.

**Graphical abstract:** 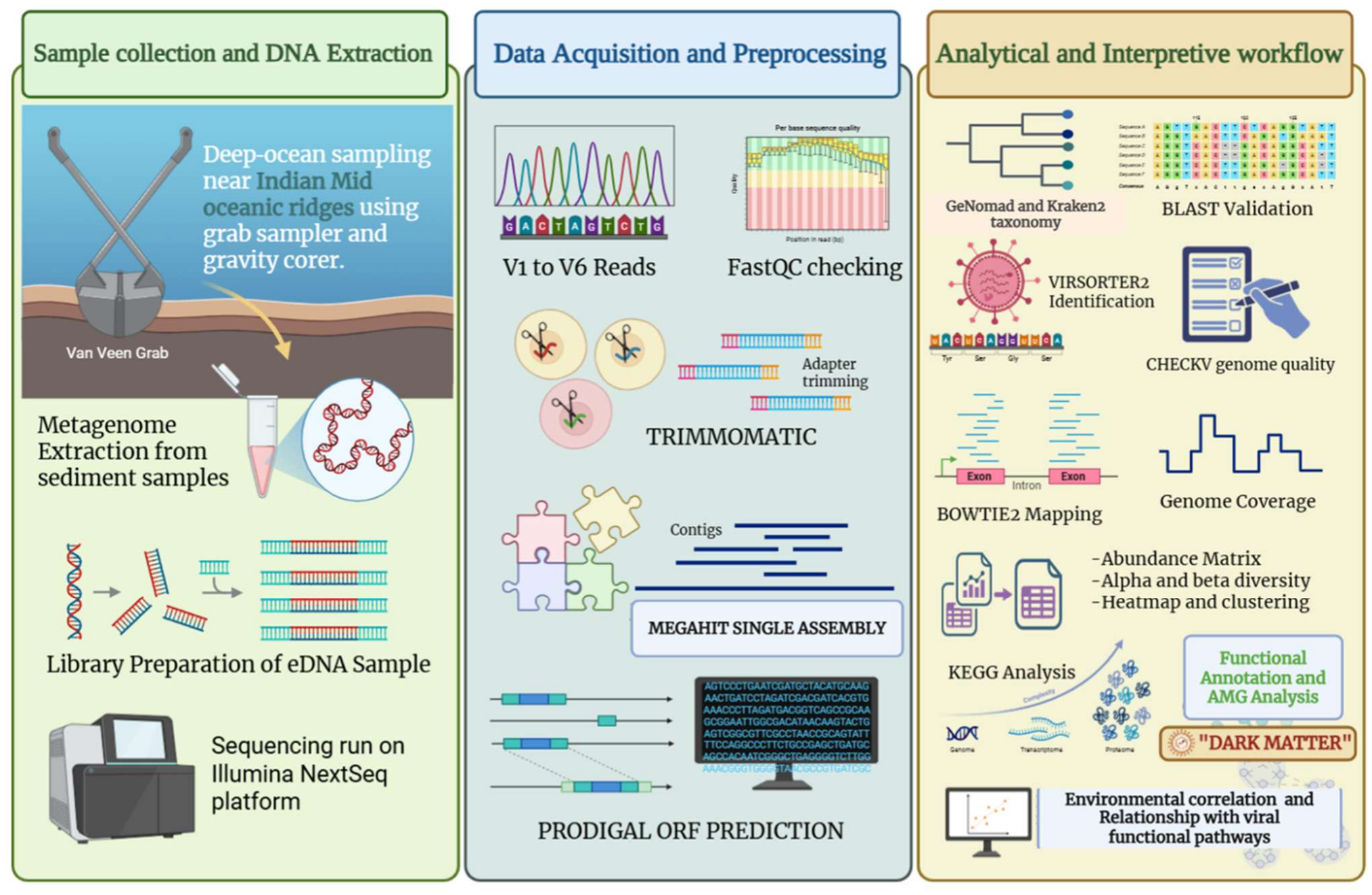

## Introduction

The deep sea represents one of the largest and least explored ecosystems on Earth, encompassing a wide range of geological, chemical and biological environments. It plays an important role in global biogeochemical cycles through processes involving microbial production, organic matter degradation, nutrient regeneration and sediment–water interactions. Deep-sea environments include seamounts, cold seeps, polymetallic nodule fields, hydrothermal vents and mid-ocean ridges, each characterized by distinct physicochemical conditions that support diverse microbial communities (1). Among these environments, mid-ocean ridges are prominent geological structures formed by the movement and separation of tectonic plates at divergent boundaries. Extending approximately 65,000 km across the global ocean, these submarine mountain systems are characterized by seafloor spreading, hydrothermal circulation and complex sedimentary processes (2, 3).

The Indian Ocean floor contains an extensive ridge-and-basin system comprising the Carlsberg Ridge (CR), Central Indian Ridge (CIR), Southwest Indian Ridge (SWIR) and Southeast Indian Ridge (SEIR). These ridge systems exhibit different spreading rates and geological characteristics, with the CIR, SWIR and SEIR converging near the Rodrigues Triple Junction (RTJ), approximately 25°30′S (4). Hydrothermal circulation along these ridges generates chemically and thermally distinct environments through interactions between seawater and underlying crustal rocks. Several hydrothermal vent fields have been identified along the Indian Ocean ridge systems, where hydrothermal fluid circulation, mineral precipitation and sediment alteration contribute to spatial variation in environmental conditions and biological communities (5). These environments support diverse microorganisms, including bacteria, archaea, fungi and viruses, and provide opportunities to investigate microbial adaptation and ecological interactions under extreme deep-sea conditions (6).

Viruses are abundant biological components of marine ecosystems and play important roles in regulating microbial populations, influencing microbial community composition and mediating the transfer of genetic material. Through infection and lysis of host cells, viruses release cellular organic matter and nutrients into the surrounding environment, thereby contributing to the viral shunt and influencing marine carbon and nutrient cycling. In addition, viral interactions with microbial hosts can modify host metabolism and facilitate horizontal gene transfer. In sedimentary environments, viral lysis may influence microbial turnover and the regeneration of nutrients at the sediment–water interface (7, 8). Despite their ecological importance, the diversity, distribution and functional potential of viruses in deep-sea sediments remain less extensively characterized than those of viruses in surface ocean waters.

Previous metagenomic investigations have revealed diverse viral communities in marine sediments, with double-stranded DNA viruses and bacteriophages frequently represented among the classified sequences. Historically recognized bacteriophage groups, including members of the former Siphoviridae, Myoviridae and Podoviridae families, have been reported in marine sediment viromes (9). However, these historical morphological family classifications have undergone substantial taxonomic revision, and many environmental viral sequences remain unclassified because of the limited representation of deep-sea viruses in reference databases. Investigations of Indian Ocean marine viral communities have also reported diverse bacteriophage groups and viruses associated with different microbial hosts, indicating variation in viral composition across geographic regions and environmental conditions (10). Nevertheless, much of the Indian Ocean virome remains insufficiently characterized, particularly in deep-sea sediments associated with hydrothermal and ridge environments.

Although recent metagenomic studies have expanded knowledge of deep-sea viral diversity, several aspects of hydrothermal sediment viromes remain unresolved. These include the extent of viral sequence diversity, the distribution of taxonomic groups among sampling locations, the occurrence of shared and sample-specific viral features, and the potential metabolic functions encoded by viral genomes. Environmental conditions, including nutrient availability, organic carbon content and trace-metal concentrations, may also contribute to variation in viral communities, either directly or indirectly through their microbial hosts. However, the relationships between sediment geochemistry and viral taxonomic composition in Indian Ocean hydrothermal environments remain poorly understood (11–13). Metagenomic approaches provide an opportunity to investigate these questions by recovering viral sequences, identifying taxonomic groups, predicting functional gene repertoires and examining associations between viral abundance patterns and environmental parameters.

In this study, six sediment samples (V1–V6) collected from hydrothermal-influenced regions of the Indian Mid-Ocean Ridge were investigated using a metagenomic approach. The sampling locations included sites in the vicinity of the Edmond hydrothermal vent field (23.878°S, 69.596°E) on the Central Indian Ridge and the Mount Jourdanne hydrothermal field (27°51′S, 63°55.9′E) on the Southwest Indian Ridge, along with other ridge-associated locations. The study aimed to characterize the viral sequence diversity and quality, taxonomic composition, alpha- and beta-diversity patterns, and shared and sample-specific viral features across the sediment samples. In addition, functional annotation was performed to investigate viral hallmark genes and predicted metabolism-associated functions, including KEGG orthologs and pathways. Finally, environmental parameters, including nutrients, trace metals and total organic carbon, were examined in relation to viral community composition and predicted functional potential. By integrating taxonomic, functional and environmental analyses, this study provides an initial characterization of the sediment-associated virosphere in the Indian Mid-Ocean Ridge and a basis for further investigations of deep-sea viral ecology and virus–host interactions.

## Materials and Methods

### Sample collection

Deep-sea sediment samples were collected from the Indian Oceanic ridges at depths ranging between 2800 m and 4600 m during Cruise No. NCPOR–2025–1–SAA onboard the ocean research vessel South African Agulhas. Sediment sampling was performed at three distinct clusters, with two samples collected from each region. Surface sediments were retrieved using Van Veen grab samplers, while deeper layers were obtained with gravity corers. One set of samples was taken near ridge segments of the Central Indian Ridge (CIR) at 23°S, ∼69°E, in proximity to the Rodrigues Triple Junction (RTJ). A second set was collected from the Southwest Indian Ridge (SWIR) between 22°–27°S and 61°–63°E. The remaining two samples were obtained from sites located west of Mauritius Island (**Figure 1**).

**Figure 1.**
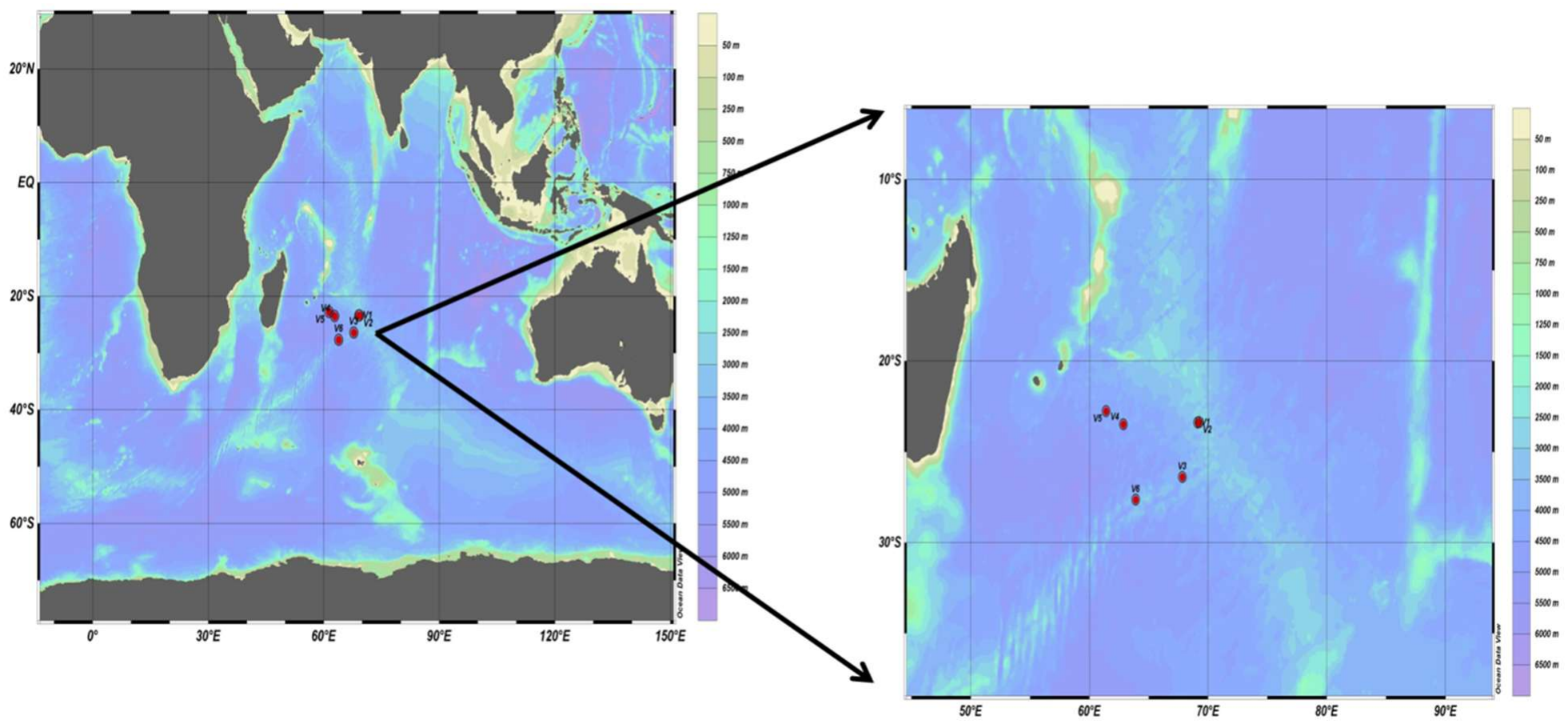
Sampling locations of sediment samples collected from the Indian Mid-Ocean Ridge system. Geographic distribution of the six deep-sea sediment sampling sites (V1–V6) within the Indian Ocean. The left panel shows the location of the study area in the Indian Ocean basin, while the right panel presents an enlarged view of the sampling stations situated along the Central Indian Ridge (CIR) and Southwest Indian Ridge (SWIR). Sampling sites were located in ridge-flank sediments influenced by hydrothermal activity, including areas proximal to the Edmond Hydrothermal Vent Field and Mount Jourdanne Hydrothermal Field. Red dots indicate the sediment sampling stations used for metavirome analysis.

### Viral particle enrichment and viral DNA extraction

Metaviral DNA extraction for this study was performed as described by Mukhopadhyay et al. 2023 (14), with slight modifications. All steps were carried out at 4° C. Briefly, a 1:10 ratio of deep-sea sediments and 1x saline-magnesium buffer (SM buffer: 50 mM Tris-HCl pH 7.5, 100 mM NaCl, 8 mM MgSO₄) with 0.01% of Tween 80 was added to each sediment sample, and the mixture was subjected to shaking in a shaker at 200 rotations per minute (RPM) for 2 hours, followed by a short pulse of sonication. This step ensures and facilitates the mechanical dislodgment of virus particles from the sediments. Then, the larger particles from the sediment samples were removed by centrifugation at 5,000 x g for 15 minutes. Supernatant was carefully collected for further processing without disturbing the pellet. Large debris and other microbial cells were removed from the supernatant by passing it through 0.45 µm and 0.2 µm vacuum filters. The virus particles from the supernatant were concentrated using tangential flow filtration (TFF) equipped with a 30 kDa capsule (Cat.No:OA030C12), pelleted with 10% (W/V) polyethylene glycol (PEG), and incubated overnight at 4° C. After incubation, the mixture was centrifuged at 11000 x g for 30 minutes, and the resulting pellets were resuspended in 1x SM buffer and stored at -20° C until viral DNA extraction. Metagenomic viral DNA was extracted using the Qiagen MinElute Virus Spin kit (Cat. no: 57704), and the quantification of the DNA was done using the Qubit fluorometer.

### Sequencing of metavirome DNA

The quantified, extracted viral metagenomic nucleic acids were subjected to whole-genome sequencing as follows: Briefly, library preparation was performed using the Illumina tagmentation kit sample preparation protocol. The size of PCR-enriched fragments was verified by examining the template size distribution, which was analyzed using the Agilent Technologies 4100 Bioanalyzer with a DNA HS D1000 TAPE. Following this, the prepared libraries were quantified using a Qubit fluorometer, with an average library size of 500 bp, and converted from nanograms to nanomoles and normalized to 750 pmol. Sequencing was performed on the Illumina NextSeq 2000 platform with 2 x 150 bp paired-end chemistry (Illumina xLEAP).

### Bioinformatics analysis of metavirome DNA

#### Quality control of metavirome sequence data

The quality of the raw reads was assessed using FastQC (v0.12.1) and MultiQC (v1.33). Parameters evaluated using FastQC were base sequence quality score (Q30), duplication levels and their length distribution, GC content, adapter contamination, and overrepresented sequences. Low-quality base reads, adapter content, and very short reads were removed using Trimmomatic (v0.40) with the following parameters: sliding window: 4:20, Minlen: 50. The cleaned reads were then rechecked for quality with FastQC, and only high-quality paired reads were retained for further analysis.

#### Sample-wise metagenomic assembly and viral genome recovery

The quality-filtered reads from each of the six samples were assembled independently, using MEGAHIT (v1.2.9). Independent assembly was performed to recover viral sequences from each sample without combining the reads into a single coassembly. Viral open reading frames (ORFs) and protein coding sequence from the assembled contigs were predicted using Prodigal (v2.6.3) in metagenomic mode. Candidate viral contigs were identified with Virsorter2 (v2.2.4) and further assessed for genome quality and completeness with CheckV (v1.1.1). CheckV classified viral sequences into complete, high-quality, medium-quality, low-quality, and not-determined categories based on the available genomic evidence, including completeness and contamination estimates.

The resulting viral sequence catalogue was used for downstream analyses, subject to the relevant filtering criteria. The number and quality categories of contigs retained for each analysis were recorded to distinguish the full candidate viral catalogue from any filtered subset. Taxonomic, abundance, diversity and network analyses were performed using the appropriate sequence sets for the corresponding analysis.

#### Viral taxonomy and abundance profiling

Viral sequences were taxonomically classified using geNomad (v1.12.0), with Kraken2 (v2.1.2) and BLAST+ (BLASTP v2.17.0) were used as complementary taxonomic evidence. Taxonomic assignments were summarized at the taxonomic ranks supported by the results, including phylum, class and family where applicable. Sequences without sufficient evidence for a reliable assignment were retained as unclassified.

The taxonomic distribution of the classified viral sequences was visualized using a Sankey plot generated in R (v4.1.2), with ggplot2, dplyr and ggalluvial. Sample-level taxonomic profiles were also summarized to examine the distribution of classified viral groups across V1–V6.

For cross-sample comparisons, the viral contigs recovered from the independent assemblies were combined into a common reference set while retaining sample-specific contig identifiers. Quality-filtered reads from each sample were mapped separately against this combined reference using Bowtie2 v2.5.4. The resulting alignments were processed using SAMtools v1.23, and viral-contig abundance was quantified in transcripts per million (TPM) using CoverM v0.80. In this DNA-based metagenomic study, TPM represents normalized sequence abundance rather than measured transcript expression.

The resulting abundance estimates were compiled into a contig-by-sample matrix containing abundance values for each samples. This matrix was used for comparative abundance analyses and for constructing taxonomic abundance profiles. Because the reference contained contigs from independent assemblies, contig identifiers and their sample origins were retained during matrix construction and downstream analyses.

### Alpha- and Beta-Diversity Analyses

Alpha- and beta-diversity analyses were conducted in R using the vegan package (v2.7.3). Alpha diversity was assessed using richness, Shannon diversity and Simpson diversity indices to describe within-sample diversity. These metrics were calculated from the relevant viral abundance or community table used for the analysis.

Beta diversity was evaluated using Bray–Curtis dissimilarity to quantify differences in viral community composition among the six sediment samples. Principal coordinates analysis (PCoA) was performed to visualize compositional relationships among the six sediment samples.

### Pairwise Bray–Curtis dissimilarity and SIMPER-style contribution analysis

Pairwise Bray–Curtis dissimilarities were calculated for all 15 combinations of V1–V6: V1–V2, V1–V3, V1–V4, V1–V5, V1–V6, V2–V3, V2–V4, V2–V5, V2–V6, V3–V4, V3–V5, V3–V6, V4–V5, V4–V6 and V5–V6. These comparisons were used to describe the magnitude of compositional differences between individual samples.

A descriptive similarity Percentages (SIMPER)-style contribution analysis was performed using relative-abundance profiles to identify the viral contigs contributing most strongly to pairwise differences. The ten highest-contributing contigs and their cumulative contributions were summarized for each comparison. The analysis was used to identify the principal contributors to observed dissimilarities and was not interpreted as a permutation-based significance test. Because the study comprised six samples without biological replication, the diversity, ordination, pairwise and contribution analyses were interpreted descriptively. These analyses characterize differences among the sampled metaviromes and do not establish statistically replicated differences among geographical regions.

### Shared, core, and sample-specific viral populations

Shared and sample-specific viral populations were examined using presence–absence profiles across V1–V6. Viral populations detected in all six samples were defined as the core virome for this dataset. Populations detected in two to five samples were classified as shared, whereas populations detected in only one sample were classified as sample-specific or unique.

UpSet plot visualization was generated using UpSetR (v1.4.0) in R (v4.5.1) to summarize intersections among samples and identify shared and sample-specific viral populations. These classifications were based on the presence–absence criteria applied to the selected viral population dataset.

### Family-level viral abundance analysis

A family-level abundance matrix was generated from the TPM estimates associated with classified viral contigs. The ten viral families with the highest summed TPM abundance across the six samples were selected for top-ten family heatmap. In these heatmaps, viral families were represented as rows and samples as columns. Contigs lacking family–level classification were excluded from this analysis. Heatmap is generated in R using the pheatmap with readr, dplyr, tidyr, and stringr. A brown colour gradient was used to display the abundance patterns and scale range from 0 to 4 to illustrate differences in family-level abundance patterns.

### Gene prediction and functional annotation

Predicted prodigal protein sequences were used to annotate functionally against the Kyoto Encyclopedia of Genes and Genomes (KEGG) database (KEGG KOfam Database). KofamScan (v1.3.0) with KEGG Orthology (KO) database assigned KO identifiers to the protein sequences, and a KO abundance table was generated for each sample. Then, potential functional pathways for the metaviral communities were mapped by using the KEGG Mapper Reconstruction tool. Viral hallmark genes and their functional characteristics were screened and manually curated from the functionally annotated predicted proteins. The abundance was calculated using Python (pandas), and category-wise distributions were visualized using Matplotlib.

Functional assignments were interpreted as predictions supported by sequence annotation and database comparisons. They were not treated as direct evidence of gene expression or metabolic activity.

### Auxiliary Metabolic Genes and Metabolic Potential of Viral Communities

Functionally annotated proteins from all six samples were compared to investigate predicted metabolic functions associated with central carbon metabolism, carbohydrate metabolism, nucleotide metabolism, lipid metabolism, energy metabolism and elemental cycling.

Putative auxiliary metabolic genes (AMGs) were interpreted based on their associated KEGG functions rather than assuming that all metabolic annotations represented confirmed AMGs. Candidate AMGs and their predicted functions were interpreted cautiously in the context of viral sequences and the available annotation evidence.

An abundance of major metabolism-associated pathways across all samples was visualized as a bubble plot while, a treemap was used to summarize their relative contributions to the predicted functional repertoire.

### Environmental Analysis and Correlation Assessment

All six metavirome sediment samples were subjected to 17 environmental parameters. It consists of seven nutrient parameters – Silicate, Inorganic Phosphate, Ammonia, Nitrite, Nitrate, Total Dissolved Nitrogen (TDN), and Total Dissolved Phosphorus (TDP); nine Heavy metal analyses – nickel, copper, cadmium, mercury, lead, zinc, manganese, cobalt, and chromium; and total organic carbon content (TOC) (15–16). Certified Reference material was used to calibrate heavy metal analysis. TOC was analyzed using the SKALAR Primacs TOC analyzer based on the high-temperature catalytic combustion method as per APHA 2012 (17).

Spearman’s rank correlation coefficient (ρ) was performed to examine relationships among environmental parameters. Nitrite was excluded from the correlation analysis because its concentration was zero across all six samples, resulting in no variation. The remaining 16 environmental parameters were included in the pairwise correlation analysis. Exhaustive permutation testing (720 permutations) was used to evaluate statistical significance, and p-values were adjusted using the Benjamini–Hochberg false discovery rate (FDR) procedure. The environmental dataset was processed and organised using the Python libraries pandas (version 3.0.6) and NumPy (version 2.5.3). Pairwise relationships among environmental parameters were visualised using a correlation heatmap generated with Seaborn (version 0.13.2) and Matplotlib (version 3.11.1).

### Environmental relationships with viral taxonomic Groups

The relationships between environmental parameters and viral taxonomic groups were examined using the previously generated pathway abundance dataset. Viral abundance values were organised across the six sediment samples and integrated with the corresponding environmental measurements. Data integration, filtering, and preparation of family-level abundance matrices were performed using the Python libraries pandas and NumPy. The relationships between viral family abundance and environmental parameters were visualised using a family-level correlation heatmap generated with Seaborn and Matplotlib.

### Environmental associations with viral metabolic potential

Spearman’s rank correlation analysis was performed to evaluate associations between measured environmental variables and major viral KEGG metabolic pathways across the six sediment samples. Environmental variables included TOC, phosphate, silicate, TDP, and selected heavy metals, while major viral metabolic pathways were derived from KOfam/KEGG annotation. Correlation coefficients were calculated for environmental parameter–pathway pairs, and associations with an absolute correlation coefficient (|ρ|) of ≥0.80 were retained for network visualization. The correlation network was generated using Python libraries, including pandas, SciPy, NetworkX and Matplotlib. Positive and negative associations were represented by different edge colours.

### Statistical Analysis and Visualization

The software, database, and R packages used in this study, with their versions, are summarized in Supplementary Table S1. The analyses included alpha-diversity indices, Bray–Curtis dissimilarities, PCoA, pairwise comparisons, descriptive SIMPER-style contribution analysis, taxonomic abundance plots, family-level heatmaps, UpSet plots, functional-category visualizations, environmental correlation analysis, viral taxon–environment and pathway–environment association.

Pairwise dissimilarities and SIMPER-style contributions were interpreted descriptively. No permutation-based significance was inferred from the contribution analysis. Environmental correlations were assessed using Spearman’s rank correlation coefficient (ρ). Variables with zero values were excluded in this analysis and pairwise comparison was done. Statistical significance was evaluated using exhaustive permutation testing. The resulting p-values were adjusted using the Benjamini–Hochberg false discovery rate (FDR) procedure. Associations between viral taxonomic abundance and environmental parameters were examined separately at the class and family levels using Spearman’s rank correlation, followed by exhaustive permutation testing and Benjamini–Hochberg FDR correction.

### Data availability

The metavirome sequencing data were deposited in the NCBI Sequence Read Archive (SRA) under Bioproject accession PRJNA1490306. The associated sample accessions are SAMN61421293, SAMN61421294, SAMN61421295, SAMN61421296, SAMN61421297, and SAMN61421298.

## Results

### Sequencing quality and read preprocessing

The raw reads quality of metavirome sequences by FastQC and MultiQC revealed consistent sequencing quality (average read length ranging between 144.97 – 147.83 bp) among all the samples, with GC contents ranging from 52-62%. A total of 2.59-7.61 million paired-end reads were generated with 376.7 Mb – 1.10 Gb of sequencing data per sample; no reads were flagged as poor quality (**Table 1**).

**Table 1:** Metavirome Sequencing Quality Statistics of samples (V1-V6)

| **Sample name** | **Raw paired-end reads** | **Clean paired-end reads** | **% re-tained** | **Total bases** | **GC (%)** | **Average read length (bp)** |
|---|---|---|---|---|---|---|
| V1 | 4,674,632 | 4,404,031 | 96.87 | 681.0 Mb | 57 | 145.83 |
| V2 | 3,670,509 | 3,577,626 | 95 | 541.9 Mb | 61 | 147.83 |
| V3 | 7,612,159 | 7,379,318 | 96 | 1.10 Gb | 60 | 144.97 |
| V4 | 2,587,671 | 2,505,636 | 96 | 376.7 Mb | 52 | 145.73 |
| V5 | 3,536,047 | 3,434,920 | 95 | 519.5 Mb | 62 | 147.12 |
| V6 | 3,889,567 | 3,613,750 | 95 | 568.4 Mb | 61 | 146.31 |

### Sample-wise metagenomic assembly and viral genome recovery

Assembly statistics for six hydrothermal sediment viromes varied substantially, ranging from 33,724 (V6) to 72,381 (V4) assembled contigs. The total assembly size ranged from 42.2 MB (V6) to 71.7 MB (V5), with N50 values ranging from 1,148 bp (V4) to 4,732 bp (V1). The maximum contig length ranged from 164,189 bp in V6 to 867,458 bp in V5, indicating the recovery of several long genomic fragments from the metavirome sediments.

Virsorter2 identified 1,319 putative viral sequences from the assembled contigs, with the V1 sample showing the highest viral contig recovery (306), followed by V3 (271), V5 (212), V6 (205), V2 (192), and V4 (133). CheckV classified them into 9 complete viral genomes, 3 high-quality viral genomes, 15 medium-quality viral genomes, 590 low-quality viral genomes, and 702 undetermined-completeness viral genomes.

Prodigal predicted a total of 6,523 viral protein-coding genes from the recovered viral metagenomes. Of these 4,164 proteins were functionally annotated with the annotation percentage ranging from 60.7% (V1) to 68.3% (V3). This indicates that the majority of the proteins were linked to functional categories. At the same time, the remaining were hypothetical or previously uncharacterized viral genes that represent potential viral dark matter (**Table 2**).

**Table 2:**
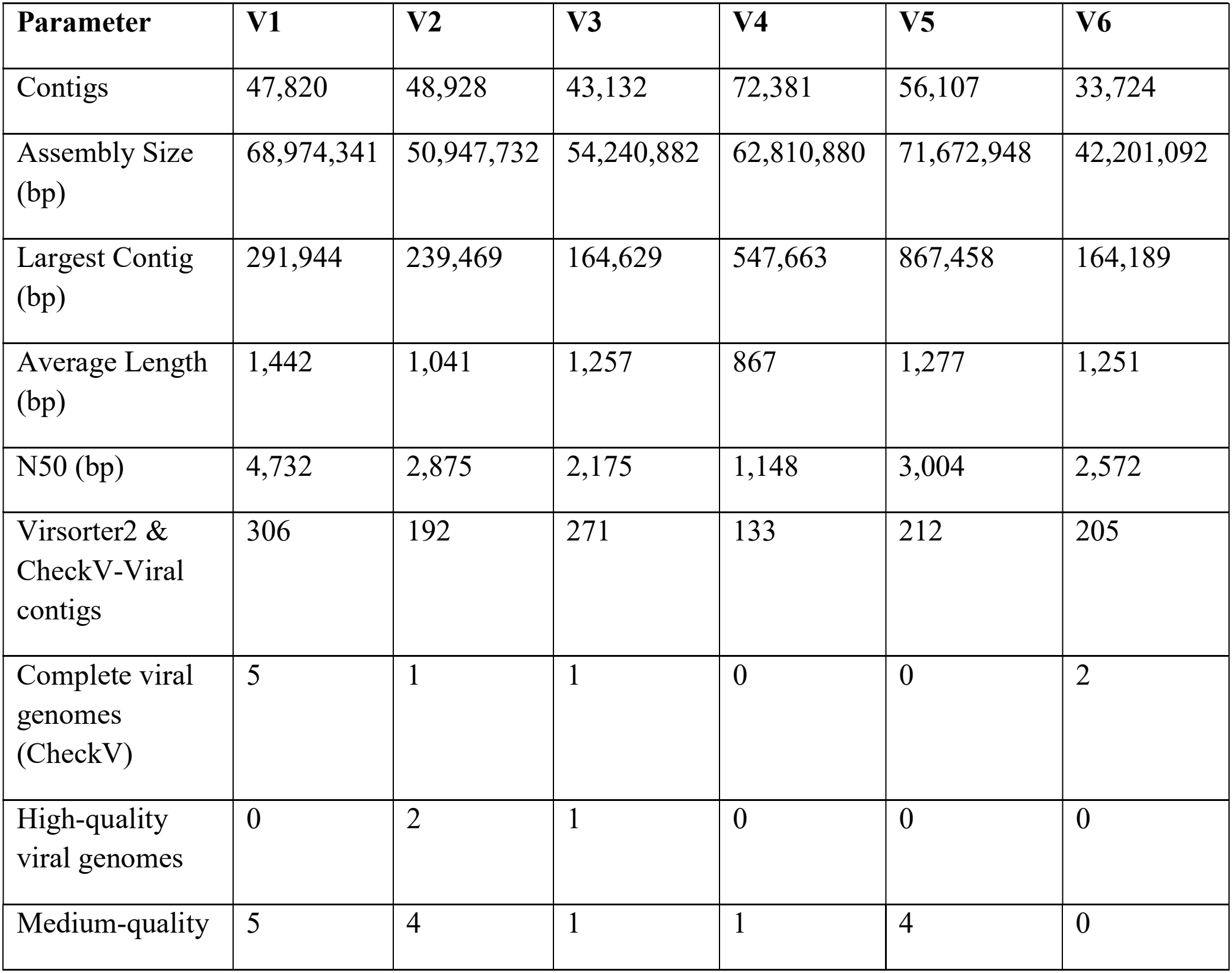
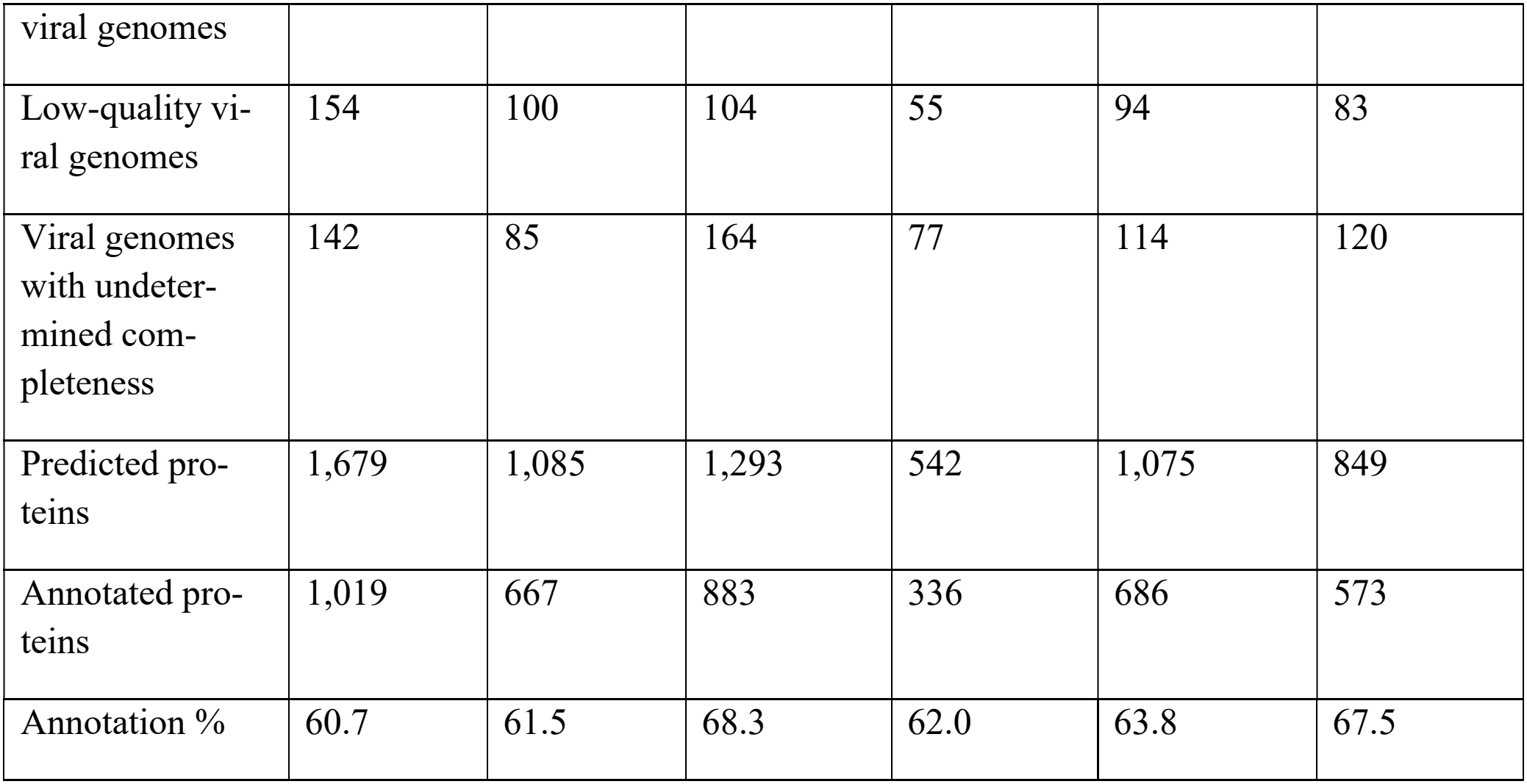
Metavirome assembly statistics and viral genome recovery of assembled samples (V1–V6)

| **Parameter** | **V1** | **V2** | **V3** | **V4** | **V5** | **V6** |
|---|---|---|---|---|---|---|
| Contigs | 47,820 | 48,928 | 43,132 | 72,381 | 56,107 | 33,724 |
| Assembly Size (bp) | 68,974,341 | 50,947,732 | 54,240,882 | 62,810,880 | 71,672,948 | 42,201,092 |
| Largest Contig (bp) | 291,944 | 239,469 | 164,629 | 547,663 | 867,458 | 164,189 |
| Average Length (bp) | 1,442 | 1,041 | 1,257 | 867 | 1,277 | 1,251 |
| N50 (bp) | 4,732 | 2,875 | 2,175 | 1,148 | 3,004 | 2,572 |
| Virsorter2 & CheckV-Viral contigs | 306 | 192 | 271 | 133 | 212 | 205 |
| Complete viral genomes (CheckV) | 5 | 1 | 1 | 0 | 0 | 2 |
| High-quality viral genomes | 0 | 2 | 1 | 0 | 0 | 0 |
| Medium-quality viral genomes | 5 | 4 | 1 | 1 | 4 | 0 |
| Low-quality vi-ral genomes | 154 | 100 | 104 | 55 | 94 | 83 |
| Viral genomes with undeter-mined com-pleteness | 142 | 85 | 164 | 77 | 114 | 120 |
| Predicted pro-teins | 1,679 | 1,085 | 1,293 | 542 | 1,075 | 849 |
| Annotated pro-teins | 1,019 | 667 | 883 | 336 | 686 | 573 |
| Annotation % | 60.7 | 61.5 | 68.3 | 62.0 | 63.8 | 67.5 |

### Viral Abundance and Taxonomic Composition

Kraken2 based classification grouped the detected viral sequences into bacteriophages, nucleocytoplasmic large DNA viruses (NCLDVs)/eukaryotic double-stranded DNA viruses, single-stranded DNA viruses, and other or unclassified viral groups (including archaeal and unclassified viruses). Bacteriophages are the dominant viral group across all samples, especially in V2 (86.6%), followed by V4 (86.4%), V5 and V6 (85.2%), V3 (79.9%), and V1 (73.0%). The second most abundant viral group across all samples was NCLDVs/eukaryotic double-stranded DNA viruses (dsDNA), with relative abundances of 3.5%, 1.7%, 2.9%, 3.5%, 3.4%, and 2.3% in V1–V6, respectively. Single-stranded DNA viruses are the third viral category, with the abundance of 0.8% in V1, 3.4% in V2, 1.0% in V3, 5.0% in V4, 2.5% in V5, and 2.1% in V6. The remaining classified and unresolved viral sequences were grouped as Other/Unclassified viruses. This fraction was highest in V1 and comparatively lower in V2–V6, reflecting differences in the proportion of reads that could be confidently assigned to the major viral groups (**Figure 2**).

**Figure 2.**
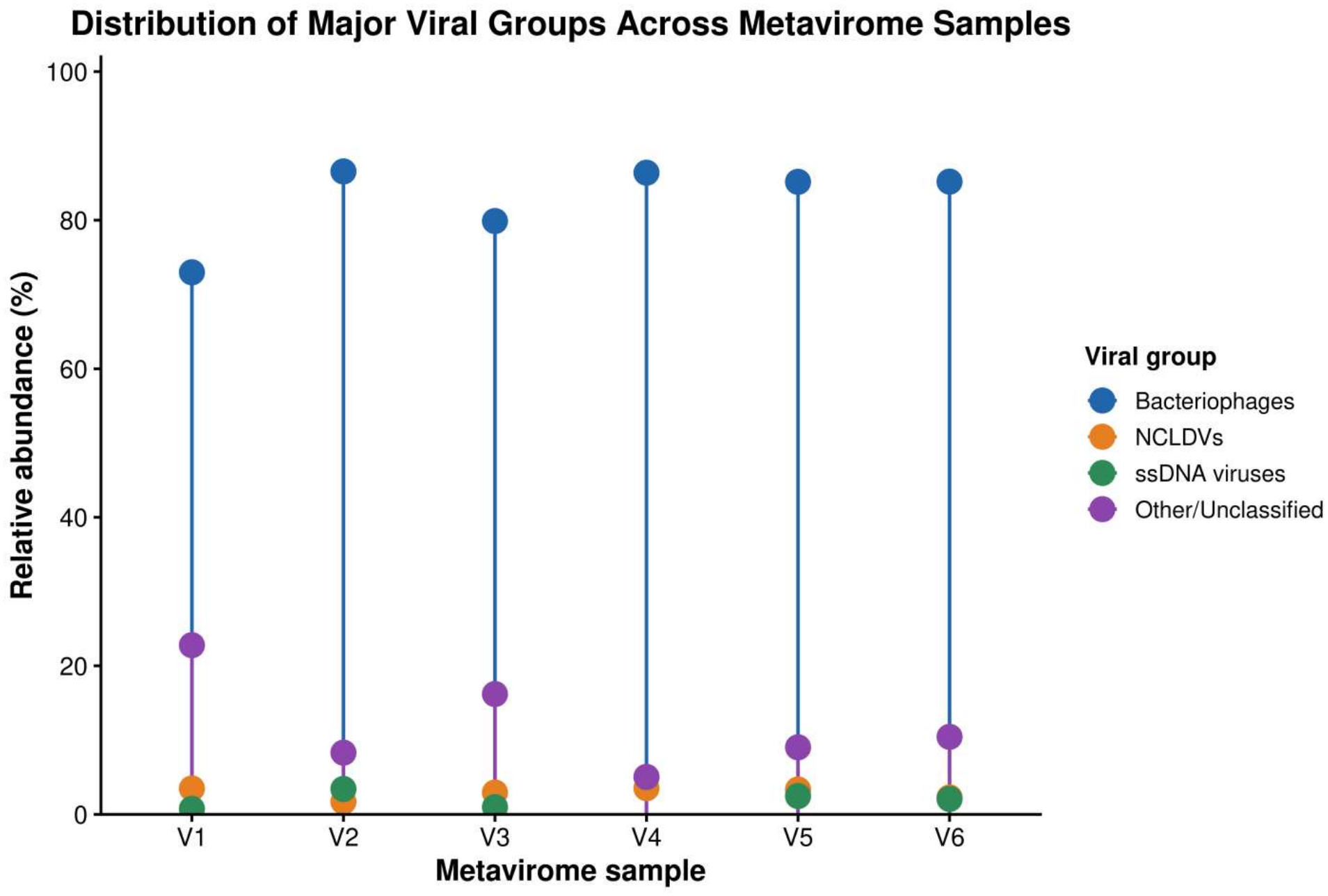
Viral category distribution across sediment metavirome samples (V1–V6). Dot plot represent the relative abundance (%) of major viral groups, including bacteriophages, RNA viruses, nucleocytoplasmic large DNA viruses (NCLDVs), eukaryotic dsDNA viruses, ssDNA viruses, and others.

Taxonomic classification using geNomad assigned 223 viral sequences to Uroviricota, Hofneiviricota, and Nucleocytoviricota, as illustrated in a Sankey plot (**Figure 3**). The majority of the viral community belongs to the phylum Uroviricota (96.1%) across all samples, primarily within Caudoviricetes, with the families Autographiviridae, Drexlerviridae, Mesyanzhinovviridae, Straboviridae, and Zobellviridae. Hofneiviricota accounted for 3.22% TPM and was detected in V1 and V2 as Faserviricetes/Inoviridae, whereas Nucleocytoviricota contributed 0.155% TPM in V2 and was assigned to Megaviricetes/Phycodnaviridae.

**Figure 3.**
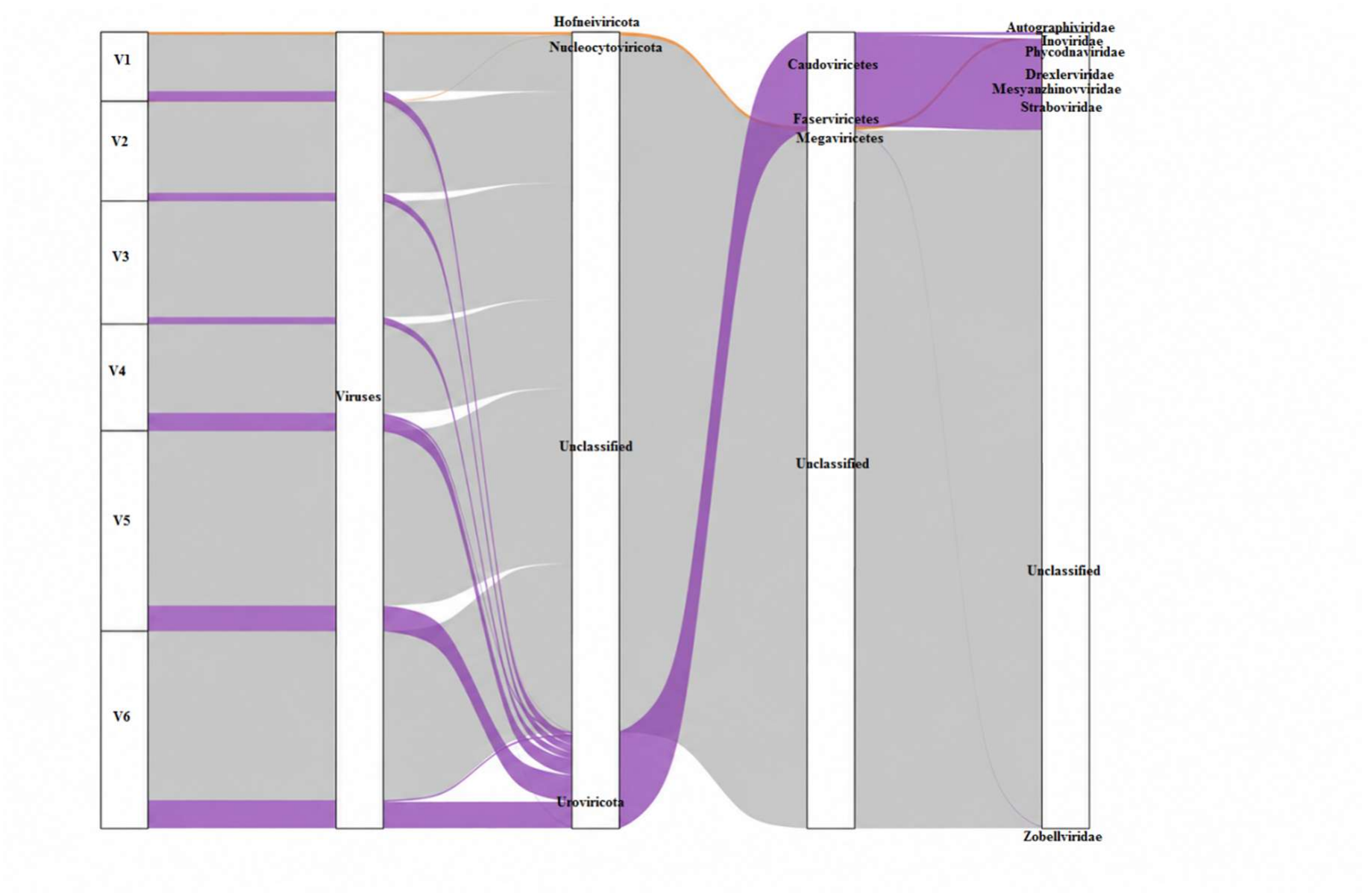
Sankey diagram representing viral taxonomic distribution across sediment samples (V1–V6).

### Alpha Diversity analysis of metavirome samples

Viral richness ranged from 845 to 947 across the six samples. V3 had the highest richness (947), followed by V2 (864), V1 (863), V4 (855), V6 (850), and V5 (845). Despite its higher richness, V3 had the lowest reported Shannon diversity (5.18) and Simpson diversity (0.9896). In comparison, V1 and V5 had the highest Shannon values (6.10 and 6.08, respectively) and Simpson values (0.9966 for both samples), indicating a more even distribution of abundance among the features represented in the diversity analysis (**Figure 4**).

**Figure 4.**
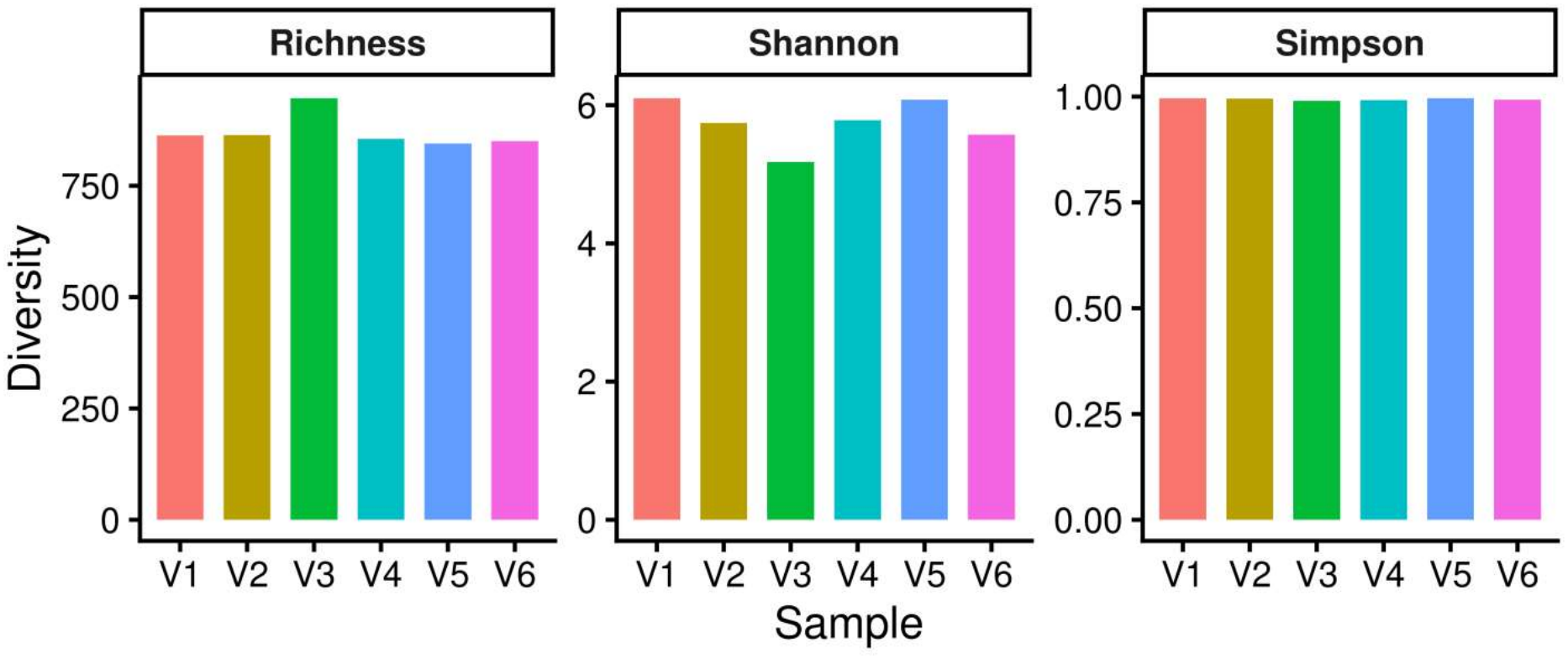
Alpha diversity of sediment viral communities. Bar plots showing Observed richness, Shannon, and Simpson indices across the six metavirome samples (V1–V6).

### Beta diversity and pairwise SIMPER analysis

PCoA based on Bray-Curtis dissimilarity revealed clear divergence and heterogeneity in the viral community among the six samples (**Figure 5**). At first, the PCoA coordinates show that 77.94% of the total variation is explained by PCoA1 (40.92%) and PCoA2 (37.02%), accounting for a considerable part of the community variation. Samples V1 and V2 were positioned on the negative side of PCoA1, whereas V3 and V6 occurred in the upper-right region and V4 and V5 in the lower-right region of the ordination. These spatial patterns indicate differences in the composition of the sampled viral assemblages; however, sample proximity in the ordination should be interpreted alongside the pairwise Bray–Curtis dissimilarities.

**Figure 5.**
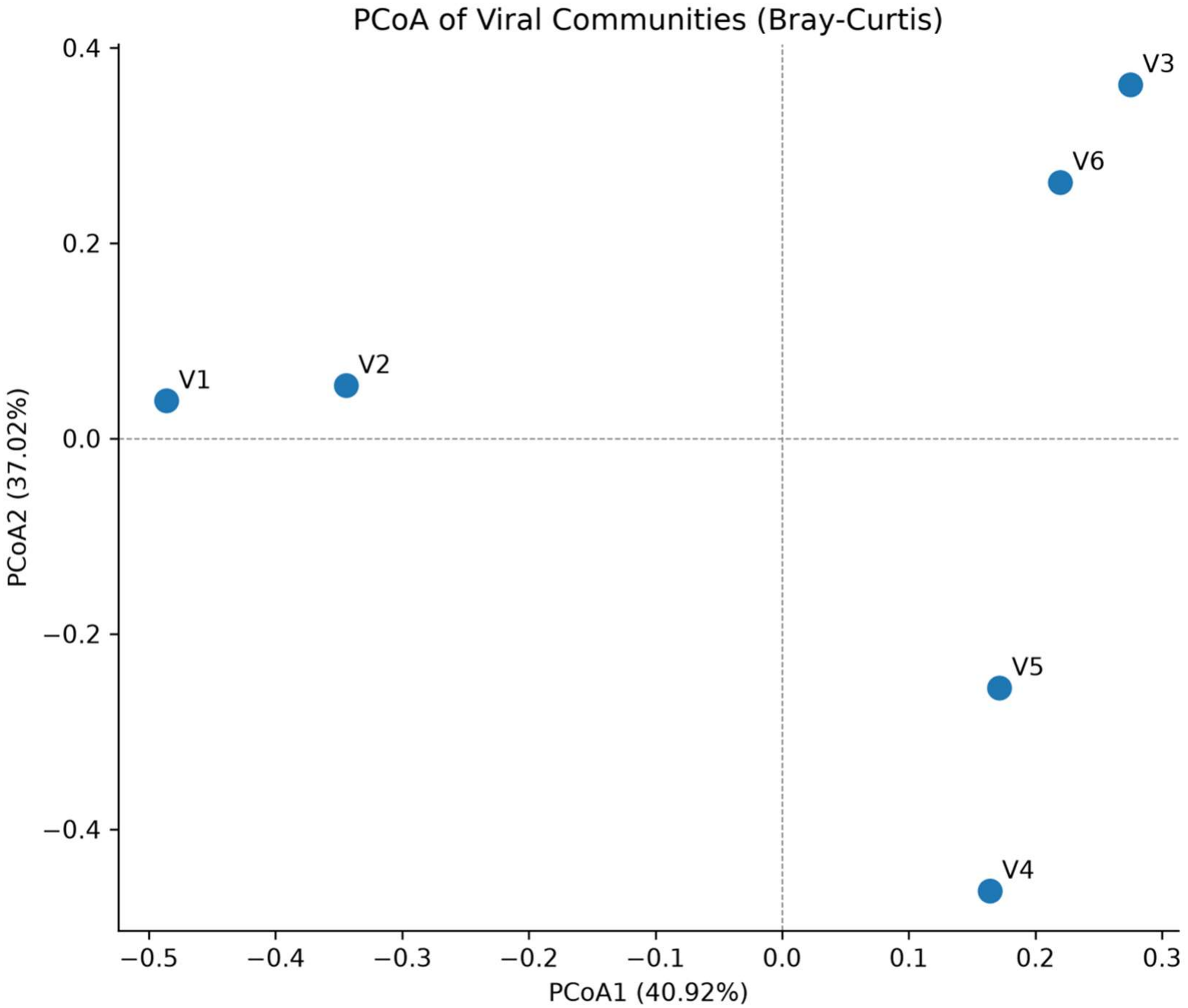
Beta diversity of sediment viral communities. Bray–Curtis PCoA showing differences in viral community composition among the six metavirome samples (V1–V6).

Pairwise Bray–Curtis dissimilarities ranged from 0.3232 to 0.9617 (**Table 3**). The lowest dissimilarity was observed between V3 and V6 (0.3232), followed by V5–V6 (0.6258) and V4– V5 (0.7582). The highest dissimilarity occurred between V1 and V4 (0.9617), followed by V1–V3 (0.9558) and V1–V2 (0.9347). These results indicate substantial variation in viral community composition across the samples.

**Table 3:**
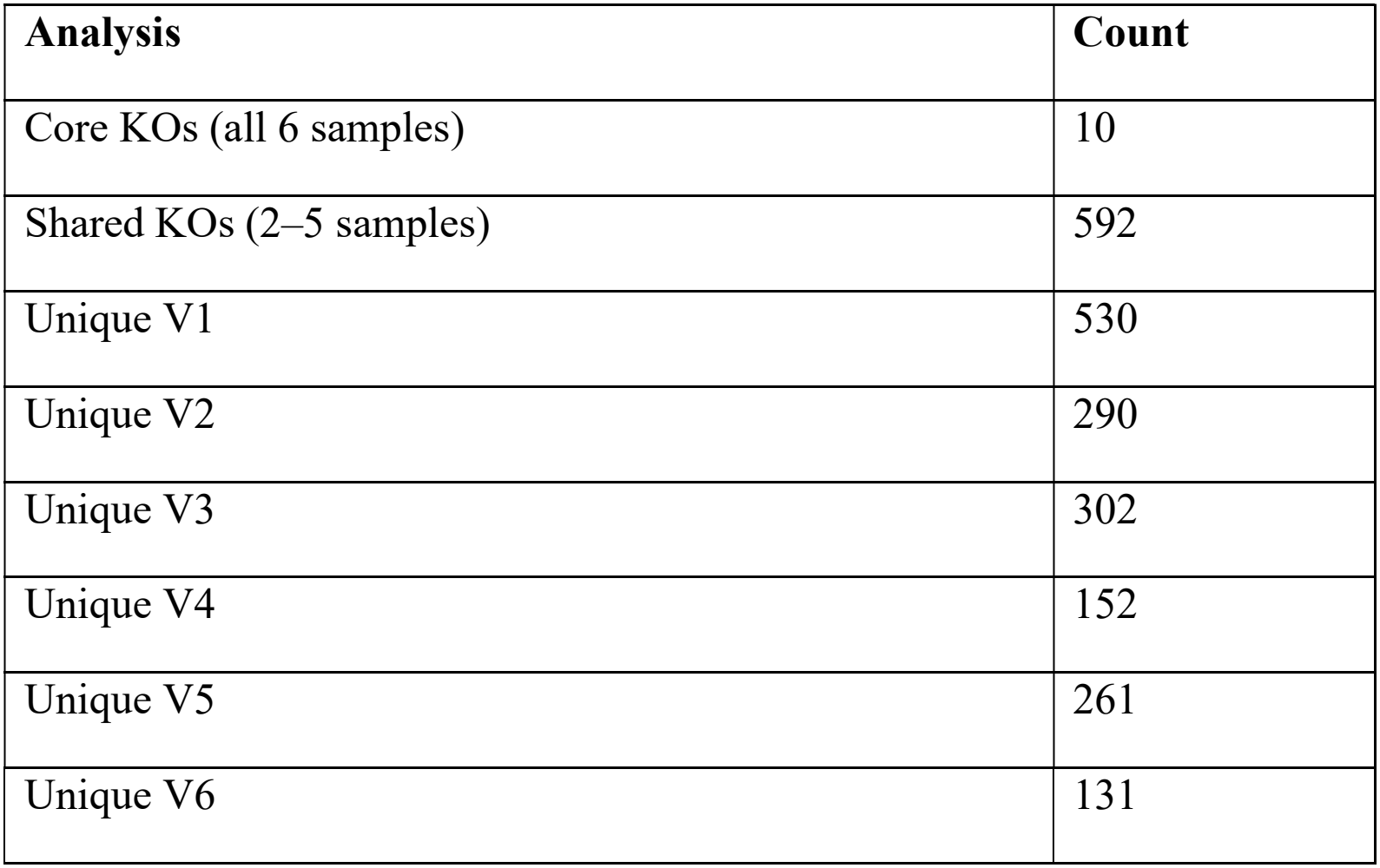
Comparative distribution of KEGG Orthologs (KOs) revealing core, shared, and sample-specific functional repertoires across six hydrothermal sediment viromes.

The descriptive SIMPER-style analysis showed that the ten leading contigs accounted for 28.35– 54.82% of pairwise dissimilarity across the 15 comparisons. Their cumulative contribution was highest for V3–V4 (54.82%), V2–V3 (53.66%), and V4–V6 (52.13%), and lowest for V1–V5 (28.35%) and V2–V5 (28.47%). Three contigs associated with the V5 assembly— V5|k141_4028||full, V5|k141_12846||full, and V5|k141_37021||full—repeatedly ranked among the leading contributors, particularly in comparisons involving V3, V4, and V6. Together, these contigs contributed approximately 30.59% of the V1–V3 dissimilarity and 33.88% of the V2–V3 dissimilarity. These results identify contigs contributing to the observed pairwise differences in viral abundance profiles. As the analysis was descriptive and did not include permutation-based significance testing, the contributions were not interpreted as statistically significant indicators.

### Shared, core, and sample-specific virome

The UpSet analysis identified 1,263 viral features across the six samples (**Figure 6**). Of these, 505 (approximately 40%) were shared across all six samples and represented the core virome detected in this dataset. A further 493 features (approximately 39%) were shared among two to five samples, while 265 (approximately 21%) were unique to individual samples. These results showed that the dataset contained both a shared component across the six sediment samples and a substantial fraction of sample-specific viral features.

**Figure 6.**
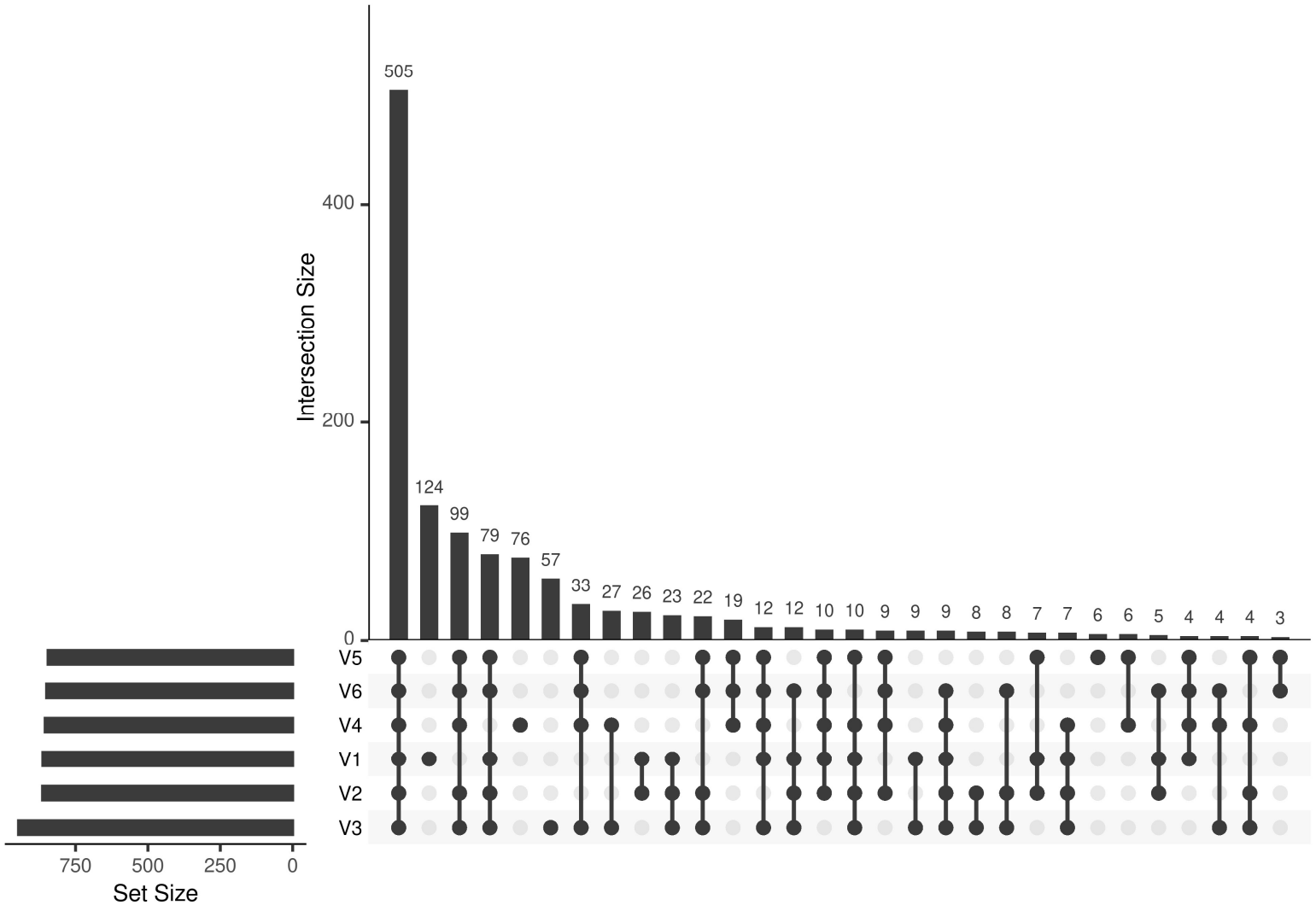
Distribution of Core and unique viral taxa among metavirome samples. UpSet plot showing the distribution of shared (core) and unique viral contigs among the six metavirome samples (V1–V6). Horizontal bars represent the total number of viral contigs in each category, while vertical bars indicate the number of viral contigs shared among different sample combinations. Connected dots denote intersections between samples, and single dots represent sample-specific viral contigs. The analysis reveals a relatively small core virome shared among all samples and a larger proportion of unique viral contigs, indicating substantial site-specific viral diversity within the Indian Mid-Ocean Ridge sediments.

### Family-level viral abundance heatmap

The family-level abundance heatmap showed differences in the distribution of classified viral families among the six sediment samples (**Figure 7**). Straboviridae showed the highest dominance across all samples, followed by Phycodnaviridae and Demerecviridae. Numerous, strong sample-specific viral families were also displayed, including Inoviridae in V1, Mesyanzhinovviridae in V2, and Drexlerviridae in V4. The remaining major families showed substantial variation across the samples, which include Kyanoviridae, Autographiviridae, Zobellviridae, and Casjensviridae. Approximately 91.4% of total viral TPM could not be assigned to the family level; therefore, the heatmap represents only the classified viral families, with unclassified viral contigs excluded. These results highlight variation in the abundance of taxonomically resolved viral families among the six sediment samples.

**Figure 7.**
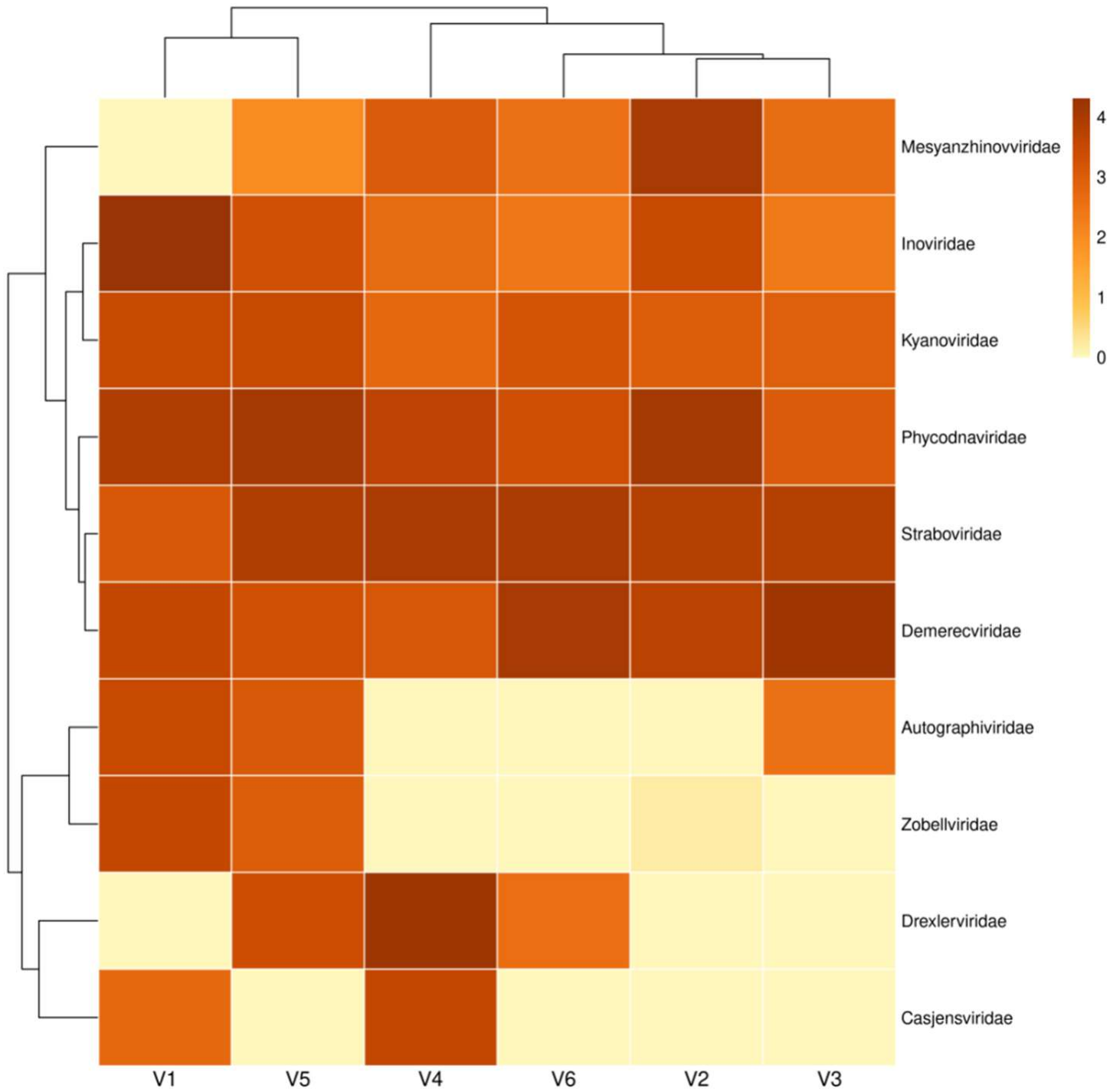
Taxonomic composition of viral communities across deep-sea sediment metaviromes. Heatmap of the top 10 viral families identified in six deep-sea sediment samples (V1–V6).

### Gene prediction and functional annotation

Functional annotation of viral proteins identified 2,268 unique KEGG Orthology (KO) identifiers across the six samples. Of these, 10 KOs were detected in all six samples, representing the shared core functional repertoire. A further 592 KOs were shared among two to five samples. The number of sample-specific KOs varied, with V1 having the highest count (530), followed by V3 (302), V2 (290), V5 (261), V4 (152), and V6 (131) (**Table 3**).

### Viral hallmark gene analysis

A total of 335 viral hallmark genes with 87 unique functions were identified across the six hydrothermal-vent viral metagenomes and classified into five major functional categories: integration/lysogeny, structural proteins, DNA packaging, replication, and other viral-associated proteins. The most abundant category is Integration/lysogeny-associated genes (141 occurrences), particularly in V1, V3, and V5. Structural proteins (78 occurrences) were abundant in V1 and V5, while replication genes (36 occurrences) were more abundant in V1 and V2. DNA packaging (44 occurrences) was also consistently detected with higher abundance in V1. Sample V4 shows lower functional genes across all the categories (**Table 4**).

**Table 4:** Distribution and abundance of conserved viral hallmark genes across six hydrothermal vent viromes.

| **Hallmark gene category** | **Functions in-clude** | **V1** | **V2** | **V3** | **V4** | **V5** | **V6** | **Total** |
|---|---|---|---|---|---|---|---|---|
| Integration/Lysogeny | Integrase, XerC, XerD, recombinases, prophage regu-lator,<br>Holin, endoly-sin, prophage endopeptidase | 29 | 28 | 29 | 9 | 29 | 17 | **141** |
| Structural proteins | Portal, capsid, head, tail, baseplate, tape measure | 22 | 13 | 12 | 8 | 20 | 3 | **78** |
| Replication | Viral DNA pol-ymerase, pri-mase, viral en-donuclease | 17 | 11 | 4 | 1 | 1 | 2 | **36** |
| DNA packaging | Terminase large, terminase small | 16 | 6 | 8 | 2 | 8 | 4 | **44** |
| Other viral-associated proteins* | Includes viral proteins that could not be con-fidently assigned to the major hallmark catego-ries but are asso-ciated with viral genomes. | 16 | 2 | 5 | 6 | 7 | 0 | **36** |

### Functional profiling of metabolism-associated KEGG pathways

The metabolic profile revealed substantial functional heterogeneity among the metavirome sediments. The major metabolic pathways identified across the viral communities are purine, pyrimidine, carbon, galactose, fructose, mannose, pentose phosphate pathway, amino, and nucleotide sugar. Additionally, the lower-abundance pathways, including fatty acid metabolism, glycerolipid metabolism, methane metabolism, nitrogen metabolism, sulfur metabolism, nucleotide metabolism, and oxidative phosphorylation, were also detected (**Figure 8**). Sample-wise comparison using a bubble plot showed that V5 exhibited the highest abundance among all samples, particularly in amino sugar and nucleotide sugar metabolism, purine metabolism, carbon metabolism, galactose metabolism, and carbohydrate-related metabolic processes. Conversely, V1 represents the lowest-metabolism-associated genes, whereas the remaining V2, V3, V4, and V6 show intermediate functional profiles with pathway-specific variation. Finally, a methane-, sulfur-, and nitrogen-metabolism-associated gene was also detected; however, at lower frequencies **(Figure 9**).

**Figure 8.**
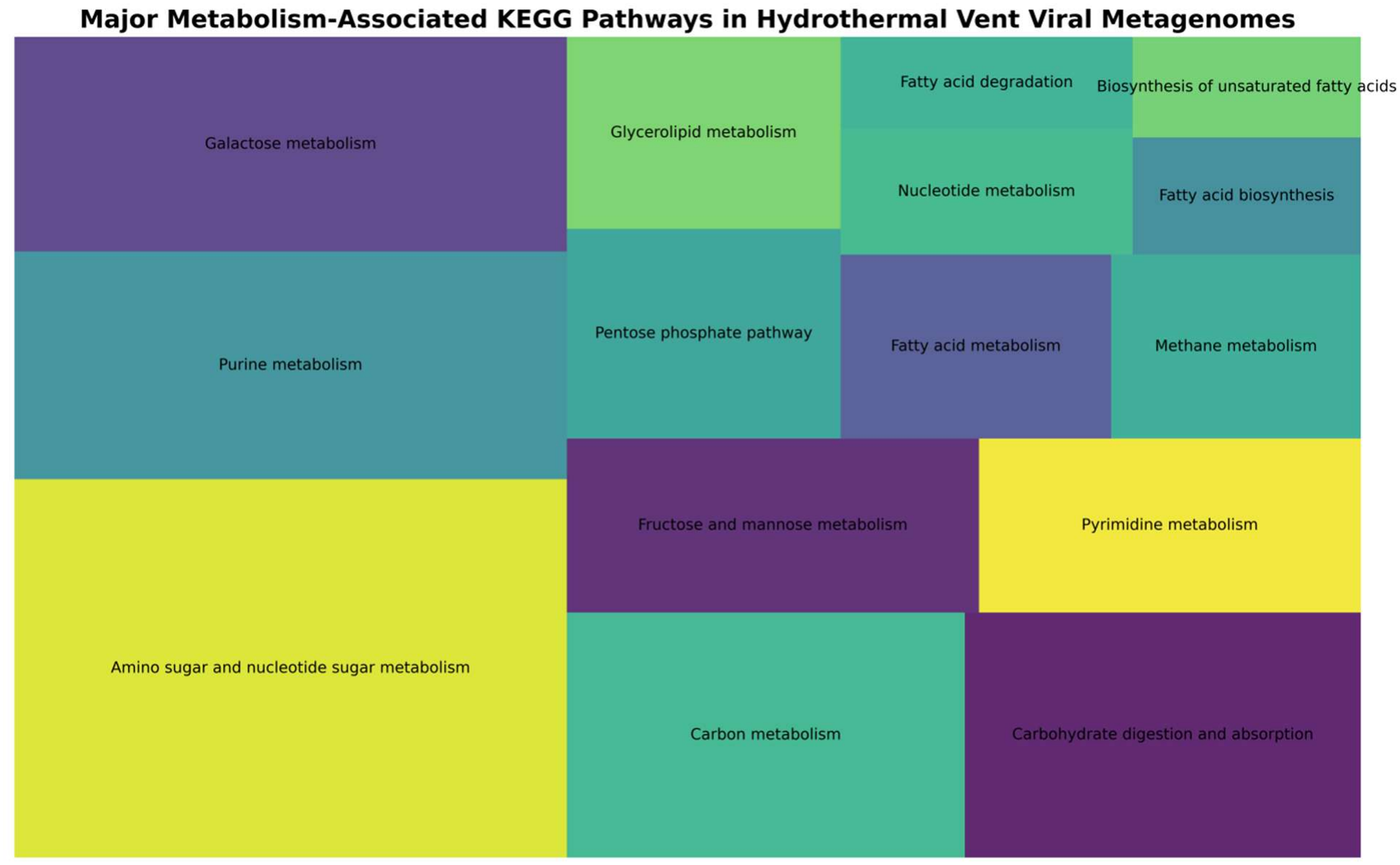
Treemap showing the dominant metabolism-associated KEGG pathways identified from viral metagenomes of hydrothermal vent sediments. The size of each rectangle is proportional to the cumulative abundance of the corresponding KEGG pathway across all six samples, illustrating the relative contribution of major metabolic functions encoded by viral genomes.

**Figure 9.**
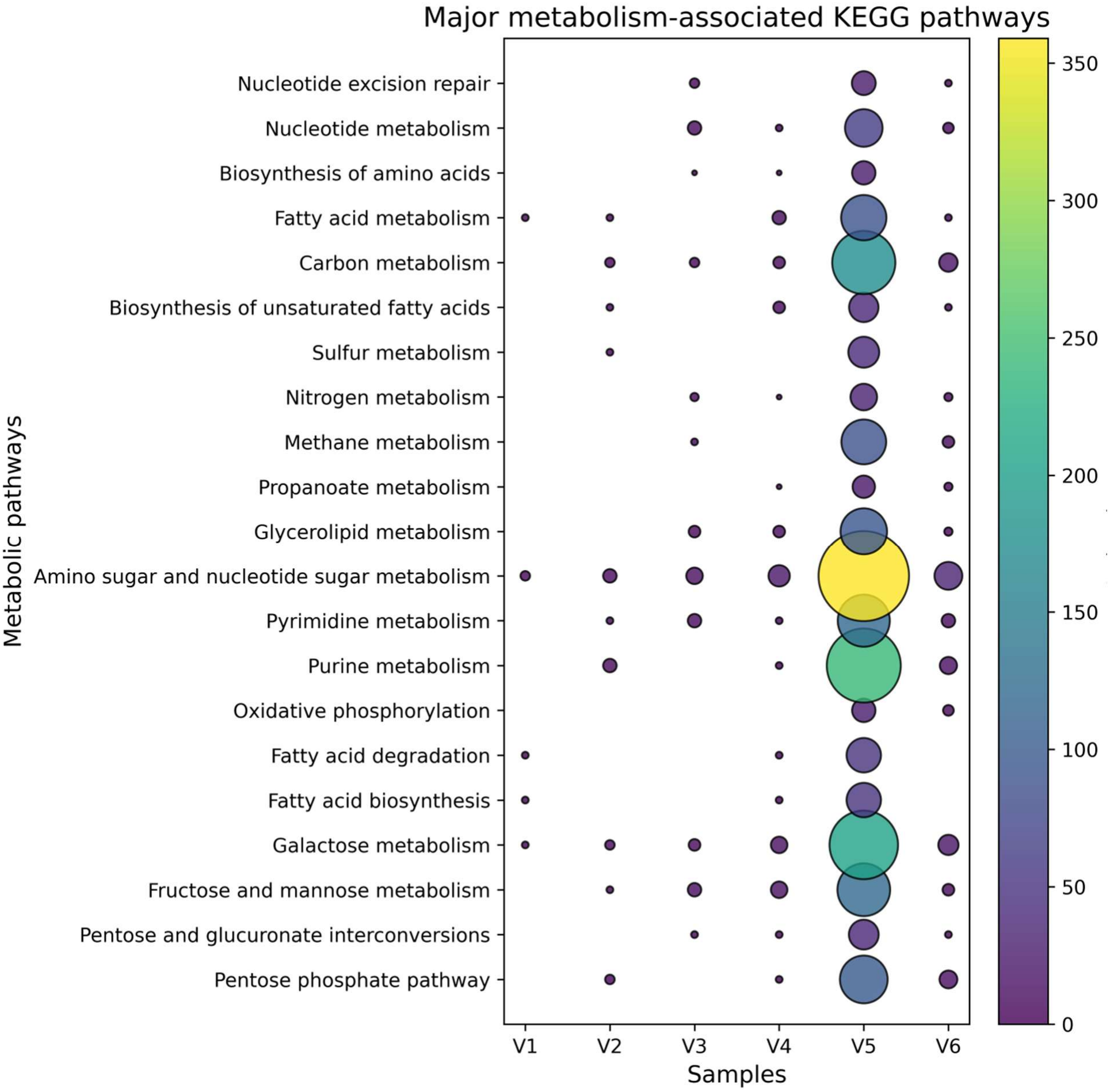
The bubble plot illustrates sample-wise variation in metabolism-associated pathway abundance across V1–V6, revealing the particularly high metabolic functional representation in V5 and comparatively lower representation in V1.

**Figure 10.**
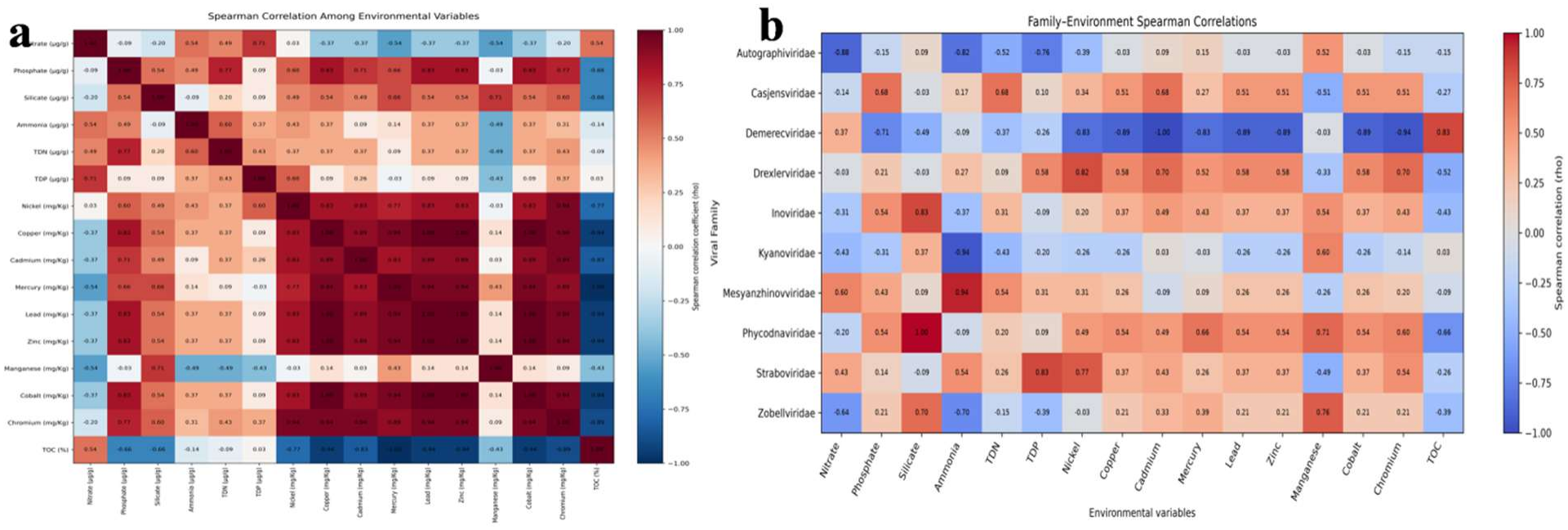
Environmental associations with viral metabolic pathways **a)** Canonical Correspondence Analysis (CCA) ordination plot showing the relationship between viral community composition and environmental variables across sediment metavirome samples (V1–V6). Blue points represent sediment samples, while red arrows indicate environmental variables influencing viral community distribution. The direction and length of each arrow represent the gradient and relative contribution of the corresponding environmental factor. **b)** Correlation network showing strong associations between environmental variables and major viral metabolic pathways in hydrothermal vent sediments. Blue nodes represent environmental parameters, whereas green nodes represent viral metabolic pathways. Red solid edges indicate positive correlations and blue dashed edges indicate negative correlations.

### Environmental correlations and relationships with viral assemblages

Spearman’s rank correlation analysis revealed several relationships among the 16 variable environmental parameters measured across the six hydrothermal-vent sediment samples (V1– V6) (**Figure-10a**). Of the 120 pairwise comparisons, seven associations remained significant after Benjamini–Hochberg FDR correction (adjusted p = 0.0476). Copper showed perfect positive correlations with lead, zinc and cobalt (ρ = 1.00). Similarly, lead was perfectly positively correlated with zinc and cobalt, while zinc and cobalt also showed a perfect positive correlation (ρ = 1.00 for all three pairs). In contrast, mercury showed a perfect negative correlation with total organic carbon (TOC) (ρ = −1.00). These results indicate similar or inverse rank patterns among the corresponding environmental variables across the six samples.

The relationships between viral family abundance and environmental parameters are presented in **Figure-10b**. Correlation coefficients varied among the ten detected viral families and the environmental variables. Several strong positive and negative rank correlations were observed. Demerecviridae exhibited a perfect negative correlation with cadmium (ρ = −1.00), whereas Phycodnaviridae showed a perfect positive correlation with silicate (ρ = 1.00). Ammonia was negatively correlated with Kyanoviridae (ρ = −0.94) and positively correlated with Mesyanzhinovviridae (ρ = 0.94). Demerecviridae also showed negative correlations with chromium (ρ = −0.94) and with copper, lead, zinc and cobalt (ρ = −0.89). However, none of the viral family–environment associations remained statistically significant after Benjamini–Hochberg false discovery rate (FDR) correction (adjusted p > 0.05). Thus, although some strong rank correlations were observed, these relationships should be interpreted as exploratory patterns rather than statistically supported associations.

### Environmental associations with viral metabolic potential

The exploratory correlation network revealed several strong associations between environmental conditions and predicted viral metabolic pathways **(Supplementary Fig.1)**. TOC showed positive correlation with several carbon- and carbohydrate-related pathways, including amino sugar and nucleotide sugar metabolism, carbon metabolism, and the pentose phosphate pathway. Several heavy metals, particularly Zn, Cu, Hg, Cr, Cd, Ni, Co and Pb, exhibited strong associations with multiple viral metabolic pathways. Purine, nucleotide, carbohydrate and fatty-acid metabolism were among the pathways showing connections with several environmental variables, indicating considerable environmental structuring of viral metabolic potential. However, these associations were selected based on the correlation coefficient threshold (|ρ| ≥ 0.80) and were considered exploratory. None of the pathway–environment associations remained significant following Benjamini–Hochberg FDR correction in the broader correlation analysis.

## Discussion

The present study provides a metagenomic characterization of viral communities in deep-sea sediments collected from the Indian Mid-Ocean Ridge, encompassing samples from the Central Indian Ridge, Southwest Indian Ridge and sites west of Mauritius. Through sample-wise metagenomic assembly, viral sequence recovery, taxonomic classification, abundance profiling, and functional annotation, the study revealed considerable variation in viral sequence composition and predicted functional potential across the six sediment samples. The massive assembly size (∼72 Mb) and the presence of 6,523 significant viral proteins indicate the complexity and genetic richness of the sediment virome. The presence of the largest contig (∼867 kb) in our metavirome dataset provides strong evidence of long viral genomic fragments and potential giant viruses. Highly diverse viral assemblages formed through the continuous deposition of organic matter and microbial biomass onto the surface floors of sediment ecosystems. Similar results were observed in many marine metavirome studies, where extensive unexplored genetic diversity and a large proportion of unknown sequences were discovered due to underrepresentation in the current viral databases (19–20).

The current study’s samples were highly diverse and dominated by bacteriophages, suggesting an ecological dynamics of kill-the-winner. This result highlights the biological significance of sediment-associated viruses in shaping microbial populations, horizontal gene transfer, and nutrient remineralization. The complexity of its host interactions provides important threshold data for interpreting viral ecology in marine ecosystems. Many previous data supported our observed results regarding the contribution of viral population in microbial balancing and their involvement in ecosystem functioning (21–22)

Taxonomic classification of the studied metavirome samples indicated that most viral sequences belonged to the Uroviricota phylum, with the dominant classes being Caudoviricetes, followed by Faserviricetes and Megaviricetes. Families of these Caudoviricetes viral sequences represented highly diverse tailed bacteriophages with several bacterial hosts. This report, once again, supports previous data showing that the marine ecosystem was dominated by Caudoviricetes, with tailed dsDNA bacteriophages as the major viral component (23–24). However, the incompleteness of the currently available marine viral database and the presence of potentially novel viral taxa prevented classification of most viral groups at the family level. The coexistence of a small core virome and a large pool of unique viral taxa indicate a highly dynamic viral ecosystem, where environmental variability promotes viral diversification while maintaining a subset of widespread viral populations. This pattern highlights the ecological importance of viruses in regulating microbial diversity and biogeochemical processes in marine environments (25–28).

Marine sediments are usually rich in organic matter, microbial biomass, and particulate nutrients, thereby continuously supporting viral persistence and host interactions. The relatively high viral diversity and richness with low Shannon and Simpson index in the V3 sample suggested that this sediment may support a stable environment and host community. In 2022, Luo et al. observed high nutrient levels and microbial activity in a region rich in viral diversity (29). Conversely, the V1 and V5 showed the highest Shannon and Simpson values, indicating a comparatively more even distribution of abundance among the features represented in the diversity analysis. These observations demonstrate that higher richness does not necessarily correspond to higher overall diversity, because the distribution of abundance among detected features also influences diversity indices. The relatively high richness in V3, together with its lower Shannon and Simpson values, suggests that its abundance distribution was less even than those of V1 and V5. These differences provide evidence of variation in the detected viral assemblages among the samples, although the underlying ecological mechanisms cannot be established from the present dataset alone (30–31).

The beta diversity in this study further highlighted differences in viral composition among the samples, indicating that this variation depends on environmental conditions. The ordination showed separation among several samples, while pairwise Bray–Curtis comparisons identified the lowest dissimilarity between V3 and V6 and the highest between V1 and V4. This suggests that these samples may harbor unique viral assemblages, possibly driven by variation in host microbial composition, nutrient availability, and heavy metal concentration. In 2009, Helton and Wommack observed a similar pattern of results across different viral communities due to variations in sediment composition, nutrient availability, and host microbial interactions (20). The descriptive SIMPER-style analysis further identified individual contigs that contributed to these pairwise differences. In particular, several contigs associated with the V5 assembly repeatedly appeared among the leading contributors in comparisons involving other samples. These findings identify sequence features contributing to the observed compositional differences, but they do not establish statistically significant differences among geographical regions because the study included only six samples without biological replication.

The limited number of conserved KOs across all samples reflects the high diversity and rapid evolution of viral genomes, where a large fraction of viral genes remains unexplored or is restricted to the currently available reference database (13).

The majority of integration/lysogeny genes across all samples suggest the prevalence of lysogenic strategies among viruses across all studied hydrothermal vents. The presence of major hallmark functions, including integrases/recombinases, terminase subunits, portal proteins, prohead protease, and structural proteins, highlights essential roles in viral genome maintenance and morphogenesis within these deep-sea viral communities (32–33). Nevertheless, the detection of these genes alone does not demonstrate that lysogeny was the predominant viral life strategy in the sampled sediments, because gene occurrence and abundance do not directly establish the infection state or replication strategy of individual viruses.

The presence of methane-, sulfur-, and nitrogen-associated pathways suggests that recovered viral sequences contained genes with predicted functions related to several metabolic processes. The enrichment of carbohydrate-, nucleotide-, lipid-, and energy-related pathways indicates that hydrothermal vent viruses possess diverse auxiliary metabolic capabilities that may influence host physiology during infection and ecosystem-level nutrient cycling (34–36). However, KEGG pathway assignments represent sequence-based functional predictions and should not be interpreted as evidence of complete metabolic pathways, direct metabolic activity or confirmed auxiliary metabolic genes. The identification of individual metabolism-associated genes does not establish that viruses independently perform these metabolic processes. Furthermore, robust identification of auxiliary metabolic genes requires consideration of viral genomic context and potential microbial contamination (37–38).

Since viruses’ lifecycles depend entirely on their hosts, environmental factors can directly shape the viral community by regulating host abundance in the marine ecosystem. In the present study copper, lead, zinc and cobalt showed identical rank ordering across the six samples, resulting in perfect positive correlations among these metals. Mercury and TOC exhibited an inverse rank relationship. These patterns suggest that the concentrations of some environmental parameters varied in a similar or opposite order among the sampled sediments. However, perfect rank correlations do not necessarily indicate common geochemical sources, equivalent concentrations or direct interactions. Additional geochemical measurements and broader spatial sampling would be needed to investigate the processes underlying these patterns.

Previous studies reported the spatial variation in heavy metals among hydrothermal fields along the Central and Southwest Indian Ridge (39–41). The presence of heavy metals in the environment creates stress (especially oxidative stress), activating dormant phages into lytic forms and altering host diversity and abundance. Hence, these heavy metals play a major role in viral ecology and facilitate gene transfer among microbial communities. Reports by Williamson et al. (2017) and Roux et al. (2016) observed elevated prophage induction and altered viral communities in metal-contaminated sediments (42–43). A similar pattern was observed in our study, which might be the reason behind the bacteriophages were the dominant group in the studied samples.

Although several strong correlations were observed between viral family abundance and environmental parameters, none remained statistically significant after FDR correction. Previous investigations have demonstrated that hydrothermal geochemistry can influence viral community composition, potentially through changes in the distribution and ecological characteristics of microbial hosts. Langwig et al. (2025) reported that the distribution of viruses associated with Campylobacterota and Gammaproteobacteria reflected differences in hydrothermal chemistry across vent environments (44). Similarly, Cheng et al. (2022) documented habitat-dependent variation in viral family composition among hydrothermal vent sediments, plumes and diffuse fluids (45). Beyond hydrothermal systems, Liang et al. (2019) demonstrated associations between deep-sea viral community structure and nutrient availability, while Hussain et al. (2025) reported shifts in the relative abundance of specific viral families along an environmental salinity gradient (46–47). In the present study, the negative association between Demerecviridae and cadmium, positive association between Phycodnaviridae and silicate, and contrasting associations of Kyanoviridae and Mesyanzhinovviridae with ammonia represent exploratory patterns that may reflect differences in the distribution of viral groups across the sampled sediments. Nevertheless, given the limited sample number and the absence of FDR-significant family–environment associations, these patterns should not be interpreted as evidence of direct environmental selection or causal relationships. Further sampling across additional hydrothermal sites and environmental gradients is required to establish whether these associations are reproducible.

Viral AMGs can reduce host biosynthetic pathway during infection, potentially influencing carbon and nutrient cycling. Associations with heavy metals are particularly relevant in hydrothermal vent environments, where evident geochemical gradients and metal-rich conditions shape microbial metabolism. Previous studies of hydrothermal vent viromes have identified viral auxiliary genes associated with carbon, nitrogen, and sulfur metabolism, supporting the role of viruses in host metabolic adaptation and biogeochemical processes (48–52). However, these correlations indicate association rather than causation. The network analysis supports a potential link between environmental conditions and viral metabolic potential, but does not demonstrate that any specific environmental factor directly activates a viral metabolic pathway.

There are a few limitations of this study that should be considered. First, the study included six sediment samples without biological replication, which restricted the statistical power and prevented robust assessment of geographical or environmental effects. Second, the short-read sequencing may restricts complete viral genome recovery and results in low-abundance viruses. Third, a larger proportion of viral sequences in this study remained unclassified due to the limited availability of current databases. This examination indicates the substantial empirical gap in marine viral databases, which are powerfully influenced by cultured viruses from well-studied environments. Finally, the environmental correlation analyses were based on six observations and should therefore be considered exploratory, even when individual environmental-variable associations remained significant after FDR correction. A future study that combines long-read sequencing, viral cultivation, metatranscriptomics, and extended sampling across the studied site with biological replication will achieve greater genome completeness and provide deeper insights into virus–host interactions and viral ecological functions.

## Conclusion

The present study provides a metagenomic overview of viral diversity, taxonomic composition and predicted functional potential in hydrothermal-vent sediments from the Indian Mid-Ocean Ridge. The identification of 1,319 candidate viral sequences highlights the diverse viral genetic material present in these deep-sea environments, although a considerable proportion remained unclassified, reflecting the limited representation of deep-sea viruses in existing reference databases. The predominance of bacteriophage-related sequences among the classified viral groups suggests that prokaryotic viruses constitute an important component of these sediment-associated viral communities.

Comparative analyses revealed both shared and sample-specific viral features, indicating variation in viral community composition among the six sediment samples. Differences in richness and diversity indices further demonstrated that viral richness did not necessarily correspond to greater community evenness. Functional annotation identified diverse predicted metabolic capabilities, including genes associated with viral structural components, DNA packaging, replication and integration, as well as several metabolic pathways. These findings suggest that the sediment-associated viral gene pool contains a range of functions potentially relevant to virus–host interactions and microbial metabolic processes. However, these annotations represent predicted functional potential rather than evidence of active metabolic processes.

Environmental assessment revealed significant correlations among selected trace metals and between mercury and total organic carbon. Although several strong associations were observed between viral families and environmental parameters, none remained significant after false discovery rate correction. Therefore, the present results do not establish statistically supported relationships between individual viral families and the measured environmental variables. Nevertheless, they provide an initial basis for investigating possible links between sediment geochemistry and viral community composition in hydrothermal environments.

Overall, this study expands the available genomic information on viruses associated with Indian Mid-Ocean Ridge hydrothermal sediments and provides a foundation for future investigations of deep-sea viral ecology and virus–host interactions. Further studies incorporating larger sample sets, biological replication, long-read sequencing, improved viral reference databases and direct virus–host interaction analyses will be essential to resolve the ecological roles of these viruses and evaluate their potential contributions to biogeochemical processes in deep-sea hydrothermal ecosystems.

## References

1. Ramadoss D, Ammanabrolu BS, Acharya A, John J, Ingole B. 2025. Deep-sea life associated with sediments and polymetallic nodules from the Central Indian Ocean Basin: Insights from 18S metabarcoding. Deep Sea Res Part II Top Stud Oceanogr [Internet]. 222:105487. 10.1016/j.dsr2.2025.105487

2. Früh-Green GL, Kelley DS, Lilley MD, Cannat M, Chavagnac V, Baross JA. 2022. Diversity of magmatism, hydrothermal processes and microbial interactions at mid-ocean ridges. Nat Rev Earth Environ [Internet]. 3(12):852–871. 10.1038/s43017-022-00364-y

3. Olive J-A. 2023. Mid-Ocean Ridges: Geodynamics Written in the Seafloor. In: Dyn Plate Tectonics Mantle Convect [Internet]. [place unknown]: Elsevier; p. 483–510. 10.1016/B978-0-323-85733-8.00018-4

4. John, Kurian P, Rajan S, Agarwal DK, Linsy P. 2022. Indian Ocean Ridge System and Seafloor Hydrothermal Activity. J Geol Soc India [Internet]. 98(2):155–164. 10.1007/s12594-022-1951-z

5. Van der Most N, Qian P-Y, Gao Y, Gollner S. 2023. Active hydrothermal vent ecosystems in the Indian Ocean are in need of protection. Front Mar Sci [Internet]. 9. 10.3389/fmars.2022.1067912

6. Ambati M, Kumar MS. 2022. Microbial Diversity in the Indian Ocean Sediments: An Insight into the Distribution and Associated Factors. Curr Microbiol [Internet]. 79(4):115. 10.1007/s00284-022-02801-z

7. Zheng X, Liu W, Dai X, Zhu Yaxin, Wang J, Zhu Yongqiang, Zheng H, Huang Y, Dong Z, Du W, et al. 2021. Extraordinary diversity of viruses in deep-sea sediments as revealed by metagenomics without prior virion separation. Environ Microbiol [Internet]. 23(2):728–743. 10.1111/1462-2920.15154

8. Williams JRA, Biddle JF. 2026. Viruses in marine sediments: a review of their effect on biogeochemistry and microbial interactions. Dudley EG, editor. Appl Environ Microbiol [Internet]. 92(4). 10.1128/aem.00275-25

9. Corinaldesi C, Tangherlini M, Dell’Anno A. 2017. From virus isolation to metagenome generation for investigating viral diversity in deep-sea sediments. Sci Rep [Internet]. 7(1):8355. 10.1038/s41598-017-08783-4

10. Williamson SJ, Allen LZ, Lorenzi HA, Fadrosh DW, Brami D, Thiagarajan M, McCrow JP, Tovchigrechko A, Yooseph S, Venter JC. 2012. Metagenomic Exploration of Viruses throughout the Indian Ocean. Gilbert JA, editor. PLoS One [Internet]. 7(10):e42047. 10.1371/journal.pone.0042047

11. Wilhelm SW, Suttle CA. 1999. Viruses and Nutrient Cycles in the Sea. Bioscience [Internet]. 49(10):781–788. 10.2307/1313569

12. Paez-Espino D, Eloe-Fadrosh EA, Pavlopoulos GA, Thomas AD, Huntemann M, Mikhailova N, Rubin E, Ivanova NN, Kyrpides NC. 2016. Uncovering Earth’s virome. Nature [Internet]. 536(7617):425–430. 10.1038/nature19094

13. Krishnamurthy SR, Wand D. 2017. Origins and challenges of viral dark matter. Virus Research, 239: 136–142. 10.1016/j.virusres.2017.02.002.

14. Mukhopadhyay A, Choudhury S, Kumar M. 2023. Metaviromic analyses of DNA virus community from sediments of the N-Choe stream, North India. Virus Res [Internet]. 330:199110. 10.1016/j.virusres.2023.199110

15. EPA US. 1996. Method 3050B: Acid Digestion of Sediments, Sludges, and Soils. In: Revision 2. Washington, DC.

16. Markager S. 2010. Practical guidelines for the analysis of seawater. Mar Biol Res [Internet]. 6(2):220–220. 10.1080/17451000903514220

17. APHA. 2012. Standard Methods for the Examination of Water and Waste Water Title. 22nd Editi. American Public Health Association AWWA, editor. [place unknown]: Water Environment Federation.

18. Bolduc B, Zablocki O, Turner D, Bin Jang H, Guo J, Adriaenssens EM, Dutilh BE, Sullivan MB. 2025. Machine learning enables scalable and systematic hierarchical virus taxonomy. Nat Biotechnol [Internet]. 10.1038/s41587-025-02946-9

19. Brum JR, Sullivan MB. 2015. Rising to the challenge: accelerated pace of discovery transforms marine virology. Nat Rev Microbiol [Internet]. 13(3):147–159. 10.1038/nrmicro3404

20. Helton RR, Wommack KE. 2009. Seasonal Dynamics and Metagenomic Characterization of Estuarine Viriobenthos Assemblages by Randomly Amplified Polymorphic DNA PCR. Appl Environ Microbiol [Internet]. 75(8):2259–2265. 10.1128/AEM.02551-08

21. Breitbart M, Bonnain C, Malki K, Sawaya NA. 2018. Phage puppet masters of the marine microbial realm. Nat Microbiol [Internet]. 3(7):754–766. 10.1038/s41564-018-0166-y

22. Yu M, Zhang M, Zeng R, Cheng R, Zhang R, Hou Y, Kuang F, Feng X, Dong X, Li Y, et al. 2024. Diversity and potential host-interactions of viruses inhabiting deep-sea seamount sediments. Nat Commun [Internet]. 15(1):3228. 10.1038/s41467-024-47600-1

23. Gregory AC, Zayed AA, Conceição-Neto N, Temperton B, Bolduc B, Alberti A, Ardyna M, Arkhipova K, Carmichael M, Cruaud C, et al. 2019. Marine DNA Viral Macro- and Microdiversity from Pole to Pole. Cell [Internet]. 177(5):1109–1123.e14. 10.1016/j.cell.2019.03.040

24. Chen C-Z, Li P, Liu L, Sun Y-J, Ju W-M, Li Z-H. 2024. Seasonal variations of microbial communities and viral diversity in fishery-enhanced marine ranching sediments: insights into metabolic potentials and ecological interactions. Microbiome [Internet]. 12(1):209. 10.1186/s40168-024-01922-w

25. Du X, Li X, Cheng K, Zhao W, Cai Z, Chen G, Zhou J. 2023. Virome reveals effect of Ulva prolifera green tide on the structural and functional profiles of virus communities in coastal environments. Sci Total Environ [Internet]. 883:163609. 10.1016/j.scitotenv.2023.163609

26. Jin M, Gong Y, Geslin C, He T, Zhang X. 2024. Editorial: The role of viruses in marine environments. Front Microbiol [Internet]. 15. 10.3389/fmicb.2024.1437050

27. He T, Jin M, Cui P, Sun X, He X, Huang Y, Xiao X, Zhang T, Zhang X. 2024. Environmental viromes reveal the global distribution signatures of deep-sea DNA viruses. J Adv Res [Internet]. 57:107–117. 10.1016/j.jare.2023.04.009

28. Piedade GJ, Schön ME, Lood C, Fofanov M V., Wesdorp EM, Biggs TEG, Wu L, Bolhuis H, Fischer MG, Yutin N, et al. 2024. Seasonal dynamics and diversity of Antarctic marine viruses reveal a novel viral seascape. Nat Commun [Internet]. 15(1):9192. 10.1038/s41467-024-53317-y

29. Luo X-Q, Wang P, Li J-L, Ahmad M, Duan L, Yin L-Z, Deng Q-Q, Fang B-Z, Li S-H, Li W-J. 2022. Viral community-wide auxiliary metabolic genes differ by lifestyles, habitats, and hosts. Microbiome [Internet]. 10(1):190. 10.1186/s40168-022-01384-y

30. Chen P, Zhou H, Huang Y, Xie Z, Zhang M, Wei Y, Li J, Ma Y, Luo M, Ding W, et al. 2021. Revealing the full biosphere structure and versatile metabolic functions in the deepest ocean sediment of the Challenger Deep. Genome Biol [Internet]. 22(1):207. 10.1186/s13059-021-02408-w

31. Cheng R, Li X, Jiang L, Gong L, Geslin C, Shao Z. 2022. Virus diversity and interactions with hosts in deep-sea hydrothermal vents. Microbiome [Internet]. 10(1):235. 10.1186/s40168-022-01441-6

32. Cuervo, A., Fàbrega-Ferrer, M., Machón, C. et al. Structures of T7 bacteriophage portal and tail suggest a viral DNA retention and ejection mechanism. Nat Commun 10, 3746 (2019). 10.1038/s41467-019-11705-9

33. Lee, S., Sieradzki, E.T., Nicol, G.W. et al. Propagation of viral genomes by replicating ammonia-oxidising archaea during soil nitrification. ISME J 17, 309–314 (2023). 10.1038/s41396-022-01341-5

34. Hurwitz BL, U’Ren JM. 2016. Viral metabolic reprogramming in marine ecosystems. Curr Opin Microbiol [Internet]. 31:161–168. 10.1016/j.mib.2016.04.002

35. Roux S, Brum JR, Dutilh BE, Sunagawa S, Duhaime MB, Loy A, Poulos BT, Solonenko N, Lara E, Poulain J, et al. 2016. Ecogenomics and potential biogeochemical impacts of globally abundant ocean viruses. Nature [Internet]. 537(7622):689–693. 10.1038/nature19366

36. Langwig, M.V., Koester, F., Martin, C. et al. Endemism shapes viral ecology and evolution in globally distributed hydrothermal vent ecosystems. Nat Commun 16, 4076 (2025). 10.1038/s41467-025-59154-x

37. Shaffer, M., Borton, M. A., McGivern, B. B., et al. (2020). DRAM for distilling microbial metabolism to automate the curation of microbiome function. Nucleic Acids Research, 48(16), 8883–8900. 10.1093/nar/gkaa621

38. Nayfach, S., Camargo, A. P., Schulz, F., et al. (2021). CheckV assesses the quality and completeness of metagenome-assembled viral genomes. Nature Biotechnology, 39, 578–585. 10.1038/s41587-020-00774-7

39. Pan, A., Yang, Q., Zhou, H., Ji, F., Wang, H., & Pancost, R. D. (2018). Geochemical impacts of hydrothermal activity on surface deposits at the Southwest Indian Ridge. Deep Sea Research Part I: Oceanographic Research Papers, 139, 1–13. 10.1016/j.dsr.2018.05.009

40. Lim, D., Kim, J., Kim, W., Kim, J., Kim, D., Zhang, L., Kwack, K., & Xu, Z. (2022). Characterization of geochemistry in hydrothermal sediments from the newly discovered Onnuri Vent Field in the middle region of the Central Indian Ridge. Frontiers in Marine Science, 9, 810949. 10.3389/fmars.2022.810949

41. Choi, K.-Y., Jung, J.-M., Oh, J.-H., Kim, H.-E., Gu, H.-S., Shin, A., Kim, D., Kim, D., Kim, Y.-S., & Kim, C.-J. (2025). Spatial variability of sediment geochemistry and meiofaunal communities in hydrothermal vent fields along the Central Indian Ridge. Marine Environmental Research, 211, 107371. 10.1016/j.marenvres.2025.107371

42. Williamson KE, Fuhrmann JJ, Wommack KE, Radosevich M. 2017. Viruses in Soil Ecosystems: An Unknown Quantity Within an Unexplored Territory. Annu Rev Virol [Internet]. 4(1):201–219. 10.1146/annurev-virology-101416-041639

43. Roux, S., Brum, J., Dutilh, B. et al. Ecogenomics and potential biogeochemical impacts of globally abundant ocean viruses. Nature 537, 689–693 (2016). 10.1038/nature19366

44. Langwig, M. V., Koester, F., Martin, C., Zhou, Z., Joye, S. B., Reysenbach, A.-L., & Anantharaman, K. (2025). Endemism shapes viral ecology and evolution in globally distributed hydrothermal vent ecosystems. Nature Communications, 16, 4076. 10.1038/s41467-025-59154-x

45. Cheng, R., Li, X., Jiang, L., Gong, L., Geslin, C., & Shao, Z. (2022). Virus diversity and interactions with hosts in deep-sea hydrothermal vents. Microbiome, 10, 235. 10.1186/s40168-022-01441-6

46. Liang, Y., Wang, L., Wang, Z., Zhao, J., Yang, Q., Wang, M., Yang, K., Zhang, L., Jiao, N., & Zhang, Y. (2019). Metagenomic analysis of the diversity of DNA viruses in the surface and deep sea of the South China Sea. Frontiers in Microbiology, 10, 1951. 10.3389/fmicb.2019.01951

47. Hussain, S., Wang, X., Pan, C., Chen, S., Xie, J., Mahtab, N., Hou, S., & Li, S. (2025). Salinity-driven shifts in estuarine viral community composition and diversity near the Shenzhen coast. Applied and Environmental Microbiology. 10.1128/aem.00407-25

48. Danovaro R, Dell’Anno A, Corinaldesi C, Magagnini M, Noble R, Tamburini C, Weinbauer M. 2008. Major viral impact on the functioning of benthic deep-sea ecosystems. Nature [Internet]. 454(7208):1084–1087. 10.1038/nature07268

49. Thompson LR, Zeng Q, Kelly L, Huang KH, Singer AU, Stubbe J, Chisholm SW. 2011. Phage auxiliary metabolic genes and the redirection of cyanobacterial host carbon metabolism. Proc Natl Acad Sci [Internet]. 108(39). 10.1073/pnas.1102164108

50. Hurwitz BL, Hallam SJ, Sullivan MB. 2013. Metabolic reprogramming by viruses in the sunlit and dark ocean. Genome Biol [Internet]. 14(11):R123. 10.1186/gb-2013-14-11-r123

51. Kieft K, Zhou Z, Anantharaman K. 2020. VIBRANT: automated recovery, annotation and curation of microbial viruses, and evaluation of viral community function from genomic sequences. Microbiome [Internet]. 8(1):90. 10.1186/s40168-020-00867-0

52. Kieft K, Zhou Z, Anderson RE, Buchan A, Campbell BJ, Hallam SJ, Hess M, Sullivan MB, Walsh DA, Roux S, Anantharaman K. 2021. Ecology of inorganic sulfur auxiliary metabolism in widespread bacteriophages. Nat Commun [Internet]. 12(1):3503. 10.1038/s41467-021-23698-5

